# Salt modulates RNA polymerase post-termination dynamics and Rho targeting during osmotic adaptation

**DOI:** 10.64898/2026.12.18.775388

**Authors:** Chuying Lu, Li Yi, Can Wang, Zhihang Li, Xiangwu Ju, Ling Wang

## Abstract

Transcriptional reprogramming is central to bacterial stress adaptation, yet whether stress-associated changes in intracellular ionic conditions directly modulate RNA polymerase (RNAP) behavior remains poorly understood. Using correlative single-molecule fluorescence and optical tweezers, we show that salt composition and concentration are key determinants of RNAP fate after transcription termination. Potassium glutamate (KGlu), the major cytoplasmic salt in *E. coli*, promotes RNAP retention and one-dimensional diffusion on DNA following both intrinsic and Rho-dependent termination, whereas potassium chloride (KCl) favors dissociation. KGlu also enhances Rho-RNA engagement and broadens Rho targeting beyond canonical rut-like substrates. These effects are concentration dependent and consistent with altered RNAP binding dynamics and changes in Rho-dependent termination during osmotic stress in vivo. Together, our results identify ionic conditions as a physicochemical layer that tunes post-termination RNAP dynamics and Rho-dependent termination, potentially contributing to transcriptional reprogramming during stress adaptation.

## Introduction

Accurate and efficient transcription termination is essential for proper gene expression. In bacteria, transcription termination occurs through two primary pathways^1–3^. Intrinsic termination is encoded in the nascent RNA and typically involves formation of a GC-rich hairpin followed by a U-rich tract, which destabilizes the transcription complex and promotes RNA release. Rho-dependent termination is mediated by the hexameric ATP-dependent helicase Rho^4^. In the “catch-up” model, Rho loads onto cytosine-rich RNA regions, known as Rho utilization (rut) sites, and translocates toward the elongation complex to induce termination^3–5^. Whereas in the “standby” model, Rho is pre-associated with RNA polymerase (RNAP) and becomes activated upon termination signal^6–8^. In addition to these primary pathways, recent work suggests that collisions between converging or co-directional RNAPs can promote transcription termination at overlapping terminators and influence termination outcomes^9–11^. Despite these mechanistic differences, termination is generally thought to result in dissociation of RNAP from DNA, thereby completing the transcription cycle.

Single-molecule studies have challenged this view by showing that RNAP can remain bound to DNA and undergo one-dimensional diffusion after RNA release^12–15^. Such post-terminational diffusion has been proposed to facilitate RNAP recycling and reinitiation, thereby enhancing transcription efficiency^12–16^. However, RNAP diffusion is not consistently observed across single-molecule experimental systems^10,17–20^, and the determinants of RNAP fate after termination—dissociation versus retention and diffusion—remain poorly understood.

Here, we use correlative single-molecule fluorescence and optical tweezers to track RNAP during transcription and directly resolve its fate after termination. We find that post-termination RNAP behavior is strongly controlled by buffer salt composition: KGlu promotes RNAP retention and diffusion, whereas KCl favors dissociation. This effect is shared by intrinsic and Rho-dependent termination and reflects salt-dependent modulation of core RNAP-DNA interactions. In parallel, KGlu alters Rho-RNA engagement and broadens Rho-dependent targeting beyond canonical rut-like substrates. These effects are ion concentration sensitive and align with changes in RNAP dynamics and Rho-dependent termination observed during osmotic perturbation in vivo. Our findings therefore identify the ionic environment as a previously underappreciated regulator of post-termination RNAP behavior and Rho-dependent termination.

## Results

### Salt composition modulates RNAP fate after intrinsic termination

We previously established a single-molecule platform to directly visualize transcription elongation and termination^10^. Briefly, transcription elongation complexes (ECs) containing Cy3-labeled RNAP were assembled in vitro and stalled at a defined position by nucleotide starvation. Individual DNA molecules bearing stalled EC were tethered between optically trapped beads and imaged by confocal fluorescence microscopy. An AlexaFluor488-labeled DNA probe complementary to the pre-stall transcript enabled reliable identification of stalled ECs through simultaneous detection of RNAP and RNA signals. Upon reintroduction of all four NTPs, RNAP resumed elongation toward the terminator, allowing real-time tracking of transcription and post-termination RNAP fate (Fig.1A). In our original buffer, post-termination RNAP diffusion was rare (1%); instead, most ECs released both RNA and RNAP rapidly at the λ tR′ intrinsic terminator^10^. To test whether this behavior was terminator specific, we used template 1 containing two consecutive intrinsic terminators—λ tRʹ and T7 T_E_, which has been reported to support post-termination diffusion^12^. We still observed predominantly immediate dissociation of both RNA and RNAP (Fig.1B), indicating that terminator sequence alone did not explain the discrepancy among previous studies.

**Fig. 1:**
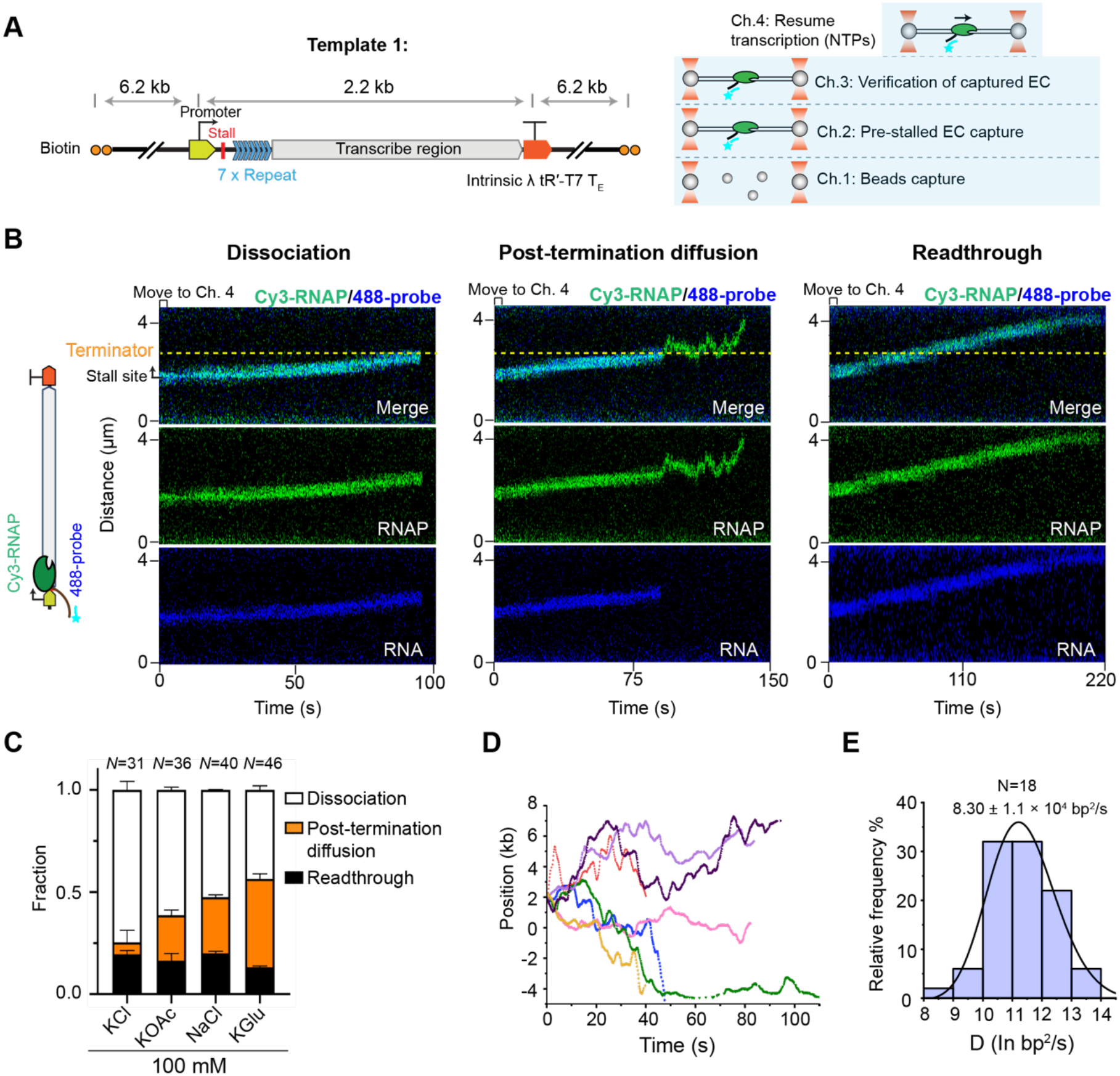
Buffer salt composition modulates RNAP fate following intrinsic termination. (**A**) (Left) Schematic of DNA template 1 containing the λ tR′-T7 T_E_ intrinsic terminator. See Table S1 for sequence and template details. (Right) Schematic of the single-molecule experimental setup. Two streptavidin-coated beads were optically trapped in Channel 1 and moved to Channel 2 to capture a DNA tether carrying a pre-stalled elongation complex (EC). The EC was assembled *in vitro* with Cy3-labeled RNAP and an Alexa Fluor 488-labeled DNA probe hybridized to the nascent RNA. After confirming a single DNA tether and the pre-stalled EC signal in the buffer-only channel (Ch. 3), the complex was transferred to Channel 4 containing NTPs to resume transcription. (**B**) Representative kymographs showing three RNAP behaviors following intrinsic termination. Cy3-RNAP and Alexa Fluor 488-hybridized RNA are shown in green and blue, respectively. Upon reaching the intrinsic terminator (yellow dashed lines), RNAP either dissociated from DNA concomitantly with RNA release (left), remained DNA bound and underwent one-dimensional diffusion after RNA release (middle), or read through the terminator(right). Autofluorescent bead regions were cropped for clarity. (**C**) Quantification of RNAP behaviors following intrinsic termination in the indicated salt buffers. Fractions of RNAP that dissociated from DNA (white), remained DNA bound and underwent diffusion after RNA release (orange), or read through the terminator (black) are shown. Numbers indicate the total number of molecules analyzed. Error bars represent mean ± SEM from two independent datasets. (**D**) Representative trajectories of RNAP undergoing post-terminational diffusion along DNA in 100 mM KGlu. RNAP positions were converted to base pairs and normalized relative to the promoter position, defined as 0 bp. (**E**) Distribution of diffusion coefficients (D) for RNAP undergoing post-terminational diffusion, estimated by linear regression of mean-squared displacement (MSD) plots from individual trajectories (n=18). The distribution was fit with a lognormal function, with the derived mean ± SEM indicated.

We occasionally noted substantial differences in transcription buffer composition across single-molecule studies. Prior force-spectroscopy experiments in which RNAP predominantly dissociated after termination^17–20^, including our own^10^, commonly used transcription buffers containing 100-200 mM KCl. By contrast, studies reporting post-termination diffusion used alternative salts, such as potassium acetate (KOAc)^12^, potassium glutamate (KGlu)^15^, or sodium chloride (NaCl)^13,14^. We therefore compared KCl, KGlu, KOAc, and NaCl in a standardized transcription buffer containing 100 mM of the indicated salt. Salt identify had little effect on termination efficiency, which remained approximately 80% across conditions (Fig.1B, C and S1), consistent with the high efficiency of this intrinsic terminator^12^. RNAP fate after termination, however, was strongly salt dependent. KGlu most strongly promoted post-termination diffusion, followed by NaCl and KOAc, with approximately 20%–50% of RNAP molecules exhibiting diffusion under these conditions (Fig.1C). Trajectory analysis yielded a diffusion coefficient of 8.3 ± 1.1 **×** 10^4^ bp^2^/s at room temperature (Fig.1D, E and S2), within the range reported previously^12^. In KCl, by contrast, most RNAP molecules dissociated directly (Fig.1C). Thus, post-termination diffusion is not an obligatory consequence of intrinsic termination but a condition-dependent RNAP fate governed by the ionic environment.

### KGlu promotes RNAP retention and diffusion after Rho-dependent termination

We next asked whether salt composition similarly controls RNAP fate after Rho-dependent termination. We replaced the intrinsic terminator with λ tR1, a well-characterized Rho-dependent terminator^21^. Template 2 initially contained a cassette of seven tandem repeats downstream of the stall site that was designed for RNA detection^10^, but also generates a C-rich transcript capable of supporting Rho loading (Fig.2A). After transfer to a channel containing NTPs and Cy5-labeled Rho, transcription resumed and rapidly generated the C-rich RNA, providing a proximal loading site for Rho. Rho binding appeared shortly thereafter and was typically transient, followed by concurrent loss of RNAP, RNA, and Rho signals, consistent with Rho-dependent termination (Fig.2B). In a subset of events, RNA and Rho signals disappeared while RNAP remained on DNA and underwent long-range diffusion (Fig.2C and S3A). The diffusion coefficient was comparable to that measured after intrinsic termination (Fig.2D, E), suggesting a common post-termination diffusive state. Similar to intrinsic termination, KGlu strongly favored RNAP retention and diffusion over dissociation following Rho-dependent termination (Fig.2F). Although approximately 40% of RNAP molecules in KCl also exhibited post-termination diffusion, these events were markedly shorter lived than those in KGlu (Fig.S3B, C). Thus, salt-dependent partitioning between RNAP dissociation and DNA-based diffusion is shared by both intrinsic and Rho-dependent termination.

**Fig. 2:**
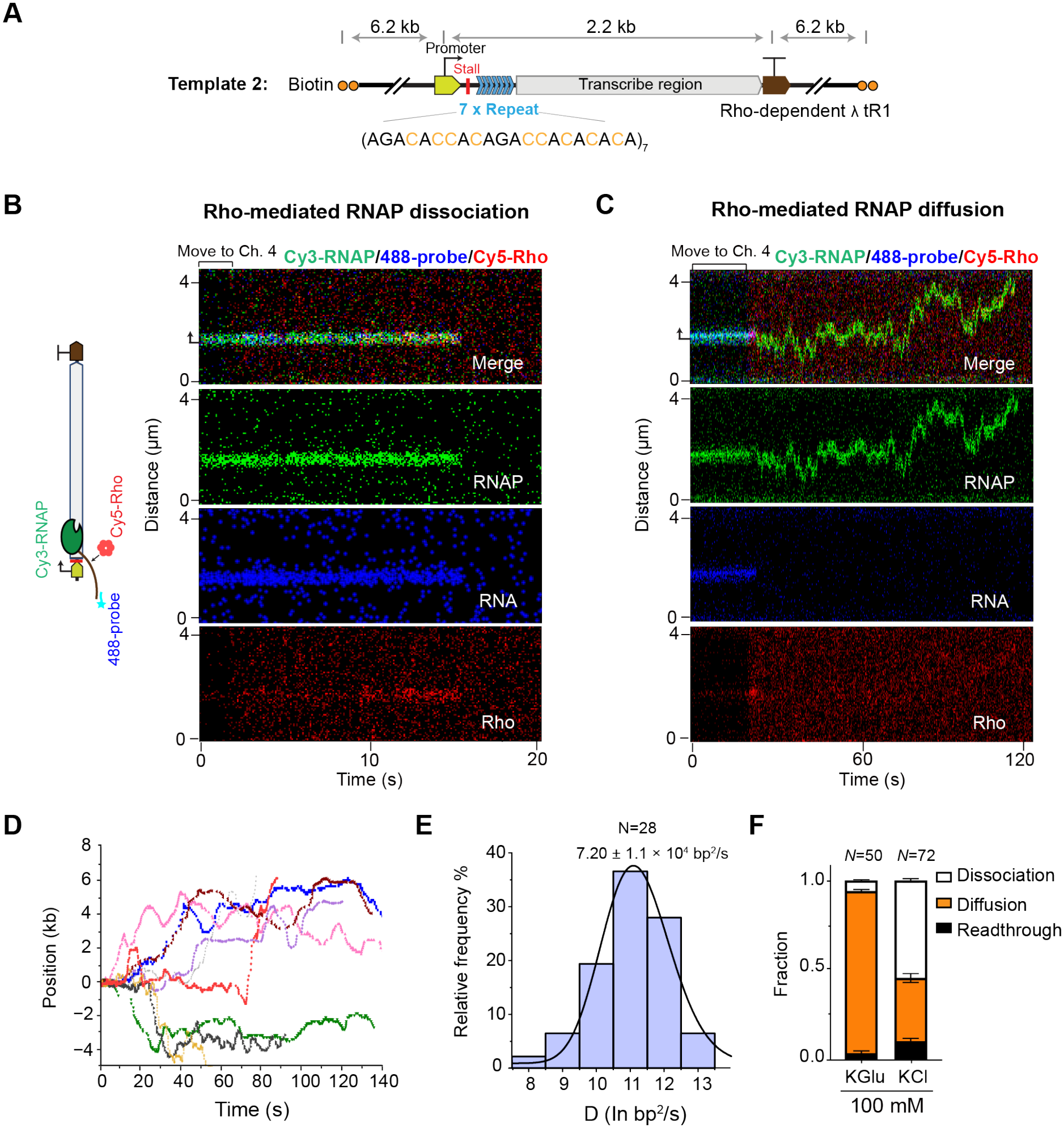
KGlu favors RNAP diffusion over dissociation following Rho-dependent termination at a C-rich rut site. (**A**) Schematic of DNA template 2 containing the Rho-dependent λ tR1 terminator. The repeat-cassette sequence is shown to illustrate its C-rich composition, which may provide a proximal Rho-loading region near the promoter. See Table S1 for sequence and template details. (**B**) Representative kymograph showing Rho-mediated RNAP dissociation and RNA release at the proximal C-rich site. RNAP, RNA, and Rho are shown in green, blue, and red, respectively. (**C**) Representative kymograph showing RNAP diffusion along DNA following Rho-mediated RNA releases at the proximal C-rich site. RNAP, RNA, and Rho are shown in green, blue, and red, respectively. (**D**) Representative trajectories of RNAP undergoing post-termination diffusion on DNA template 2 in 100 mM KGlu. RNAP positions were converted to base pairs and normalized relative to the promoter position, defined as 0 bp. (**E**) Distribution of diffusion coefficients (D) for RNAP undergoing post-termination diffusion, estimated by linear regression of MSD plots from individual trajectories (n=28). The distribution was fit with a lognormal function, with the derived mean ± SEM indicated. (**F**) Quantification of RNAP behaviors following Rho-dependent termination at the proximal C-rich site in the indicated salt buffers. Fractions of RNAP dissociation, diffusion after RNA release, and readthrough are shown. Numbers indicate the total number of molecules analyzed. Error bars represent mean ± SEM from two independent datasets.

### KGlu broadens Rho targeting and enhances Rho-dependent termination

To examine how salt composition affects Rho-dependent termination itself, we removed the repeat cassette that could provide an artificial C-rich Rho-loading region (Fig.3A). On template 3, RNAP transcribed toward the λ tR1 terminator located approximately 2 kb downstream, where Rho recruitment was followed by termination and release of RNAP and RNA (Fig.3B, left), consistent with the RNA-centered catch-up model^3–5^. Less frequently, a Rho signal appeared upstream and remained co-localized with the RNAP/RNA signal during elongation until termination (Fig.3B, right), consistent with an RNAP-associated pathway^6–8^. Because our assay cannot unambiguously distinguish Rho bound to RNAP from Rho bound to nascent RNA, and lacks the spatial resolution to resolve short-range Rho translocation, we refer to these behaviors operationally rather than assigning a unique molecular pathway. Under our conditions, the catch-up-like pathway predominates (72%).

**Fig. 3:**
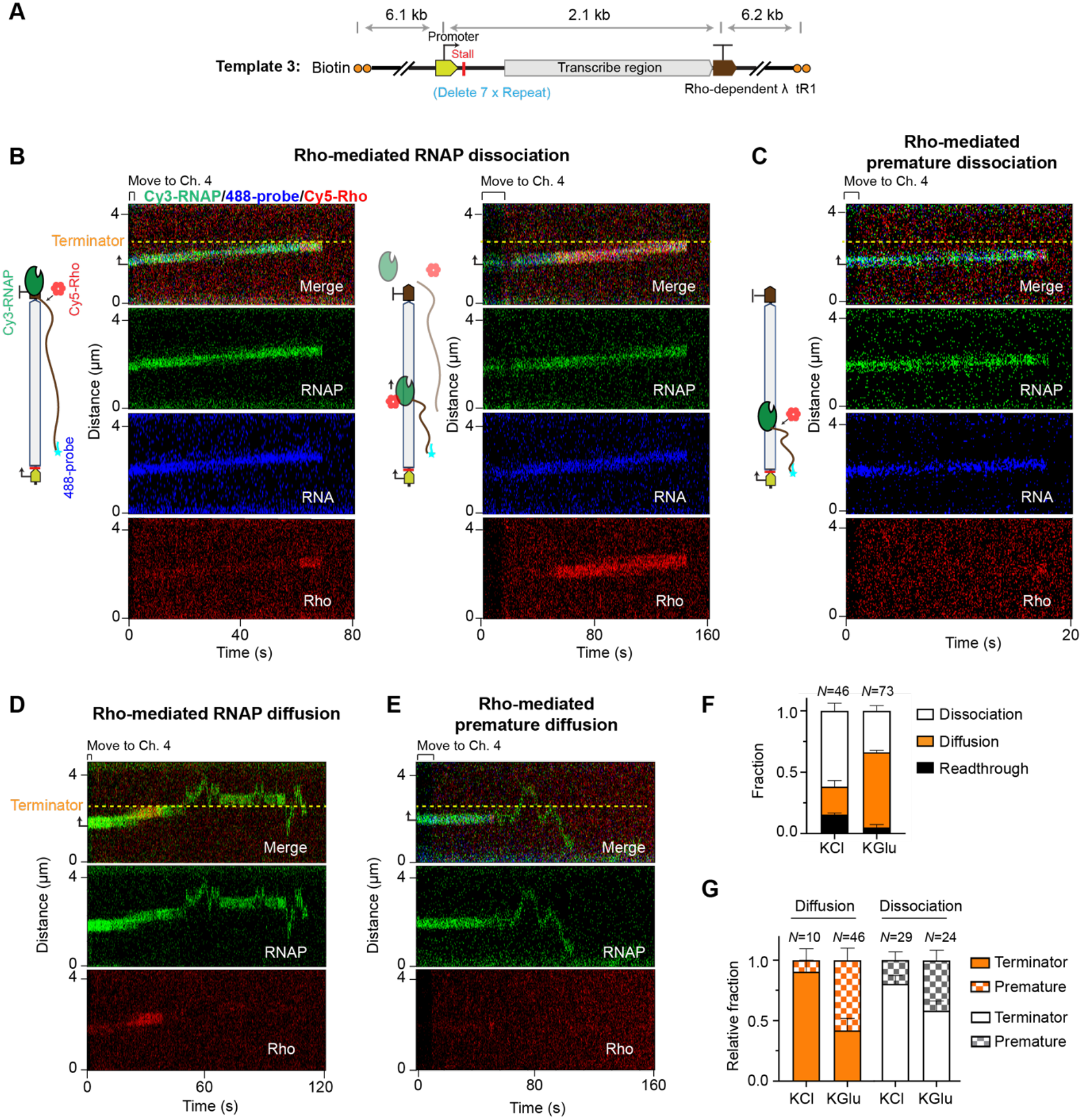
KGlu biases RNAP toward diffusion and reshapes Rho targeting. (**A**) Schematic of DNA template 3, in which the proximal C-rich repeat region was deleted, leaving the distal λ tR1 Rho-dependent terminator. See Table S1 for sequence and template details. (**B**) Representative kymographs showing Rho-mediated RNAP dissociation and RNA release upon reaching the λ tR1 terminator (yellow dashed lines). Rho was recruited either near the terminator (left) or upstream of the terminator and co-translocated with the RNAP/RNA signal (right). RNAP, RNA, and Rho are shown in green, blue, and red, respectively. (**C**) Representative kymograph showing Rho-mediated RNAP dissociation and RNA release before RNAP reached the λ tR1 terminator, defined as premature dissociation. (**D**) Representative kymograph showing RNAP diffusion after Rho-mediated RNA release at the λ tR1 terminator (yellow dashed line). RNAP and Rho are shown in green and red, respectively. (**E**) Representative kymograph showing RNAP diffusion after Rho-mediated RNA release before RNAP reached the λ tR1 terminator, defined as premature diffusion. (**F**) Quantification of RNAP dissociation, diffusion, and readthrough at the λ tR1 terminator in the indicated salt buffers. Numbers indicate the total number of molecules analyzed. Error bars represent mean ± SEM from two independent datasets. (**G**) Relative fractions of Rho-dependent RNAP dissociation or diffusion events occurring before the λ tR1 terminator (premature events) or at the terminator. Numbers indicate the total number of molecules analyzed. Error bars represent mean ± SEM from two independent datasets.

We also observed Rho-dependent RNAP release upstream of λ tR1 terminator, which we term premature dissociation (Fig.3C). Rho-induced RNAP diffusion likewise occurred either at the terminator (post-termination diffusion; Fig.3D) or upstream (premature diffusion; Fig.3E). Compared with KCl, KGlu shifted RNAP fate toward diffusion and increased the frequency of premature Rho-dependent termination events, including both premature dissociation and premature diffusion (Fig.3F, G). These observations suggest that KGlu expands the range of RNA contexts in which Rho can engage transcription complexes.

To further validate our single-molecule observations, we performed bulk transcription assays and analyzed RNA products by agarose gel electrophoresis. Three templates were examined: templates 4 and 5 contained the Rho-dependent λ tR1 terminator and a C-rich sequence, respectively, approximately 2 kb downstream of the promoter, whereas template 6 placed the C-rich sequence near the promoter (Fig.S4A). In KCl and KGlu, Rho-dependent termination generated distinct RNA products at the expected positions on templates 4 and 5 (Fig.S4B). Template 6 produced predominantly short products that were poorly resolved by agarose gel. Compared to KCl, KGlu increased the termination efficiency and led to more shorter RNA signals below the major termination band (Fig.S4B, C), likely reflecting heterogeneous premature termination products. Together, the single-molecule and bulk measurements indicate that KGlu broadens Rho targeting and enhances Rho-dependent termination under these conditions.

### KGlu promotes Rho-RNA engagement beyond canonical rut substrates

To further understand how KGlu reshapes Rho targeting, we used total-internal-reflection fluorescence (TIRF) microscopy to measure Rho-RNA binding kinetics at high throughput. We compared an RNA containing the rut-box region from λ tR1 terminator with a randomized non-rut RNA. Cy3-labeled RNA molecules were immobilized by hybridization to a biotinylated ssDNA handle, and Cy5-labeled Rho was introduced in defined buffer conditions. Rho-RNA interactions were detected as colocalized fluorescence signals (Fig.4).

**Fig. 4:**
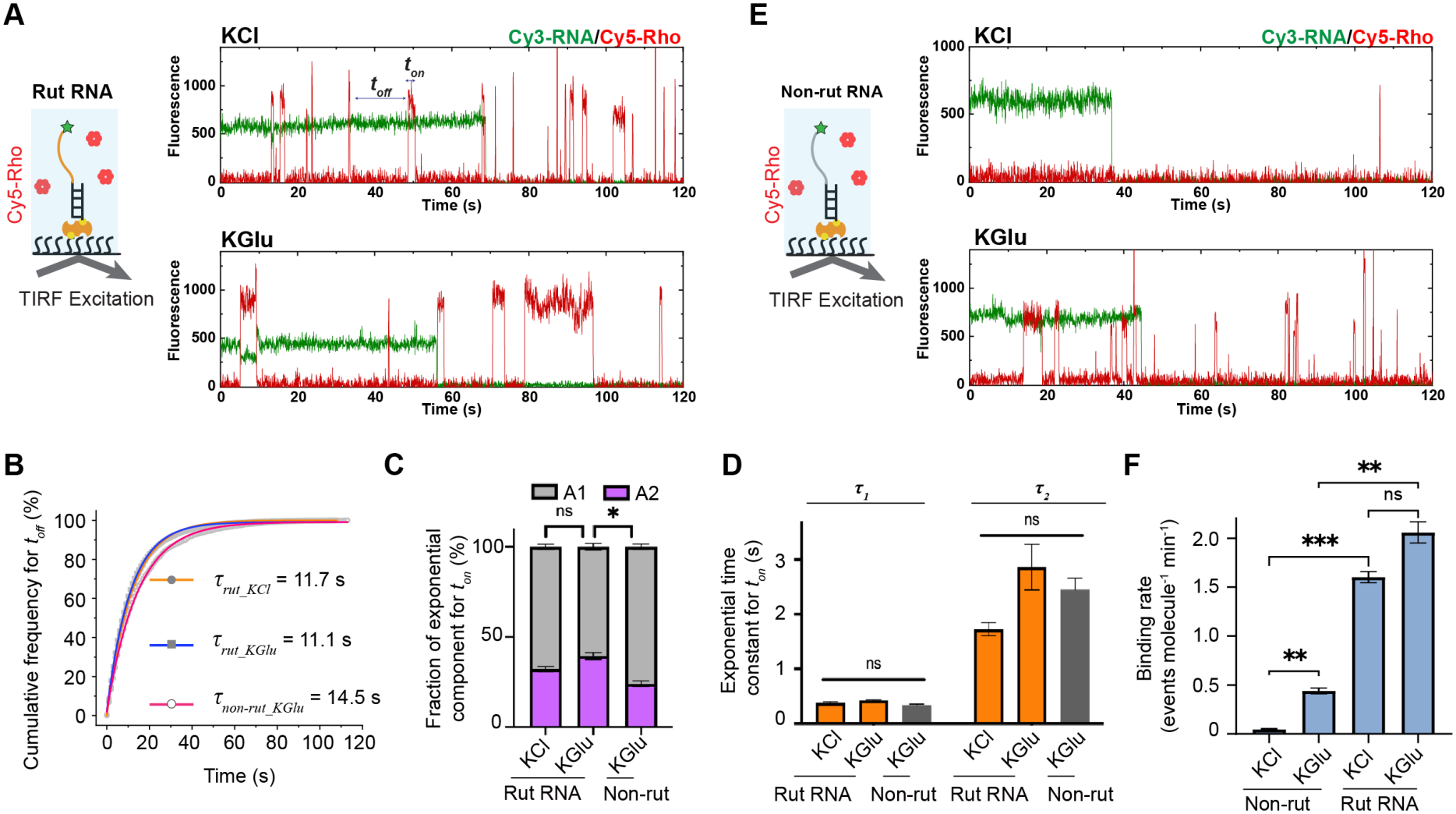
KGlu promotes Rho-RNA engagement. (**A**) Schematic of the single-molecule Rho-RNA binding assay using total internal reflection fluorescence microscopy (left) and representative fluorescence-time trajectories showing Cy5-labeled Rho binding to Cy3-labeled rut RNA under the indicated conditions (right). Waiting times between binding events (*t_off_*) and residence times of individual binding events (*t_on_*) were measured. (**B**) Cumulative distributions of Rho waiting times (*t_off_*) under the indicated conditions, fit with a single-exponential function. Numbers of binding events were 5625, 5698, and 1688 for rut RNA in KCl, rut RNA in KGlu, and non-rut RNA in KGlu, respectively. Derived time constants are indicated. (**C**) Relative amplitudes of the fast (A1) and slow (A2) components derived from double-exponential fits of Rho residence-time (*t_on_*) distributions under the indicated conditions. Error bars represent mean ± SEM from two independent experiments. Statistical significance was assessed using Welch’s one-way ANOVA followed by Dunnett’s T3 multiple-comparisons test. (**D**) Time constants of the fast (τ_1_) and slow (τ_2_) components derived from the double-exponential fits shown in Fig.S5. Error bars represent mean ± SEM from two independent experiments. Statistical significance was assessed using Welch’s one-way ANOVA followed by Dunnett’s T3 multiple-comparisons test. (**E**) Representative fluorescence-time trajectories showing Cy5-labeled Rho binding to Cy3-labeled non-rut RNA under the indicated conditions. (**F**) Rho binding rates under the indicated conditions, calculated as the total number of observed binding events normalized by the number of RNA molecules and observation time. Error bars represent mean ± SEM from two independent experiments. Statistical significance was assessed using Welch’s one-way ANOVA followed by Dunnett’s T3 multiple-comparisons test.

Real-time single-molecule trajectories showed that Rho binds rut RNA dynamically, undergoing repeated cycles of association and dissociation (Fig.4A). The waiting time between binding events (*t*_off_) was well described by a single-exponential distribution and was similar in KCl and KGlu (Fig.4B), suggesting that Rho engages rut RNA with comparable apparent binding frequencies in these two buffers. Residence times (*t*_on_) were better described by a double-exponential model, consisting of a fast component of approximately 0.3s and a longer-lived component (Fig.4C, D and S5). The fast population likely reflects transient sampling, whereas the slower population represents more stable Rho–RNA interactions. KGlu showed a trend toward increasing both the fraction and lifetime of the longer-lived population, although these differences were not statistically significant.

Rho binding to non-rut RNA was rare in KCl: approximately 6% of molecules (216/3471) displayed a detectable Rho signal, and most events were isolated, spike-like signals resembling transient nonspecific sampling (Fig.4E). In KGlu, approximately 20% of the same non-rut RNA molecules (502/2463) showed detectable Rho binding. Many molecules underwent repeated binding events, and measured residence times were comparable to those observed on rut RNA (Fig.4C-E). Because the remaining 80% of non-rut molecules in KGlu displayed few or no events during the observation window, the measured *t_off_* likely underestimates the true waiting time (Fig.4B). Binding-event frequency further distinguished the substrates. Under either salt condition, rut RNA supported higher binding rates than non-rut RNA, confirming that canonical rut-like sequences remain preferred Rho substrates (Fig.4F). Nevertheless, KGlu substantially increased productive engagement with non-rut RNA, while the major termination product remained at the expected rut-dependent position (Fig.S4B). These data indicate that KGlu does not abolish Rho sequence preference but relaxes it, allowing stable engagement with otherwise poorly recognized RNA contexts.

### KGlu stabilizes core RNAP-DNA interactions

Because KGlu promotes RNAP diffusion after both intrinsic and Rho-dependent termination, we reasoned that it likely acts on a shared late step in termination. In both pathways, disruption of the RNA-DNA hybrid within RNAP releases RNA while transiently leaving the core enzyme on DNA^3,4,22^. Related post-termination complexes can also form in vitro through sequence-independent association of core RNAP with DNA^23,24^. We therefore tested whether salt composition directly affects core RNAP-DNA interactions. When naked DNA was exposed to free Cy3-labeled RNAP core enzyme in the correlative fluorescence-optical tweezers assay, core RNAP bound rapidly and diffused extensively along DNA in KGlu (Fig.5A). Such interactions were rare in KCl (Fig.5B). The diffusion coefficient was similar to that of the post-termination complex (Fig.5C), supporting the assignment of the diffusive species as core RNAP. In the presence of σ^70^, RNAP holoenzyme did not display detectable nonspecific diffusion in either buffer, but instead localized specifically to the promoter region (Fig.S6A). Elongating RNAP also showed similar velocity and processivity in KCl and KGlu (Fig.S6B, C). Thus, the salt-dependence of post-termination diffusion most likely reflects modulation of core RNAP-DNA interactions after RNA release rather than a general effect on elongation or promoter recognition.

**Fig. 5:**
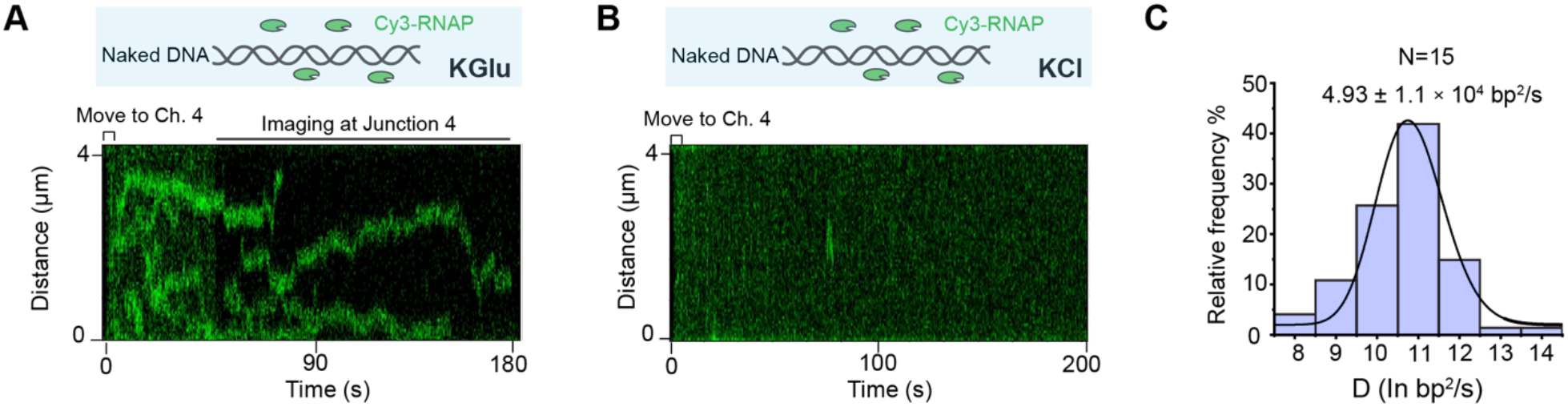
KGlu stabilizes core RNAP-DNA interactions. (**A**) Representative kymograph showing Cy3-labeled core RNAP diffusing along the DNA template 3 in KGlu buffer. After naked DNA was introduced into the protein channel, core RNAP rapidly associated with DNA, and the tether was subsequently moved to junction 4 for imaging under reduced fluorescence background. (**B**) Representative kymograph showing rare interactions between Cy3-labeled core RNAP and DNA template 3 in KCl buffer. (**C**) Distribution of diffusion coefficients (D) for core RNAP diffusing along DNA, estimated by linear regression of MSD plots from individual trajectories (n=15). The distribution was fit with a lognormal function, with the derived mean ± SEM indicated.

Together, these results indicate that KGlu biases RNAP toward DNA retention and diffusion after termination by stabilizing nonspecific core RNAP-DNA association. Compared with chloride, glutamate is a larger, more kosmotropic anion that can differentially influence protein-nucleic acid interactions^25,26^. Such ion-specific effects provide a plausible physicochemical basis for the parallel enhancement of core RNAP-DNA and Rho-RNA interactions observed here.

### Salt-sensitive RNAP dynamics and Rho-dependent termination connect to osmotic stress in vivo

We next asked whether the salt sensitivity observed in vitro is relevant to physiological changes in intracellular ionic conditions. KGlu is a major cytoplasmic salt in *E. coli* and changes dynamically during osmotic adaptation^27–31^ (Table S2). Following hyperosmotic upshift, K^+^ and glutamate accumulate rapidly to restore osmotic balance; during subsequent adaptation, compatible solutes such as glycine betaine and proline accumulate and KGlu levels drop toward homeostasis. KGlu can also influence stress-responsive transcription, including σ^S^-dependent promoters^32^. We therefore measured post-termination RNAP diffusion across 50-300 mM KGlu. For both intrinsic and Rho-dependent termination, RNAP diffusion decreased as KGlu concentration increased (Fig.6A, B). Rho binding to non-rut RNA, but not rut RNA, was likewise reduced at 200 mM KGlu relative to lower KGlu concentrations (Fig.6C). Thus, RNAP diffusion and relaxed Rho targeting are favored at low-to-moderate KGlu but are suppressed at higher KGlu concentrations that may be encountered during the early hyperosmotic response.

**Fig. 6:**
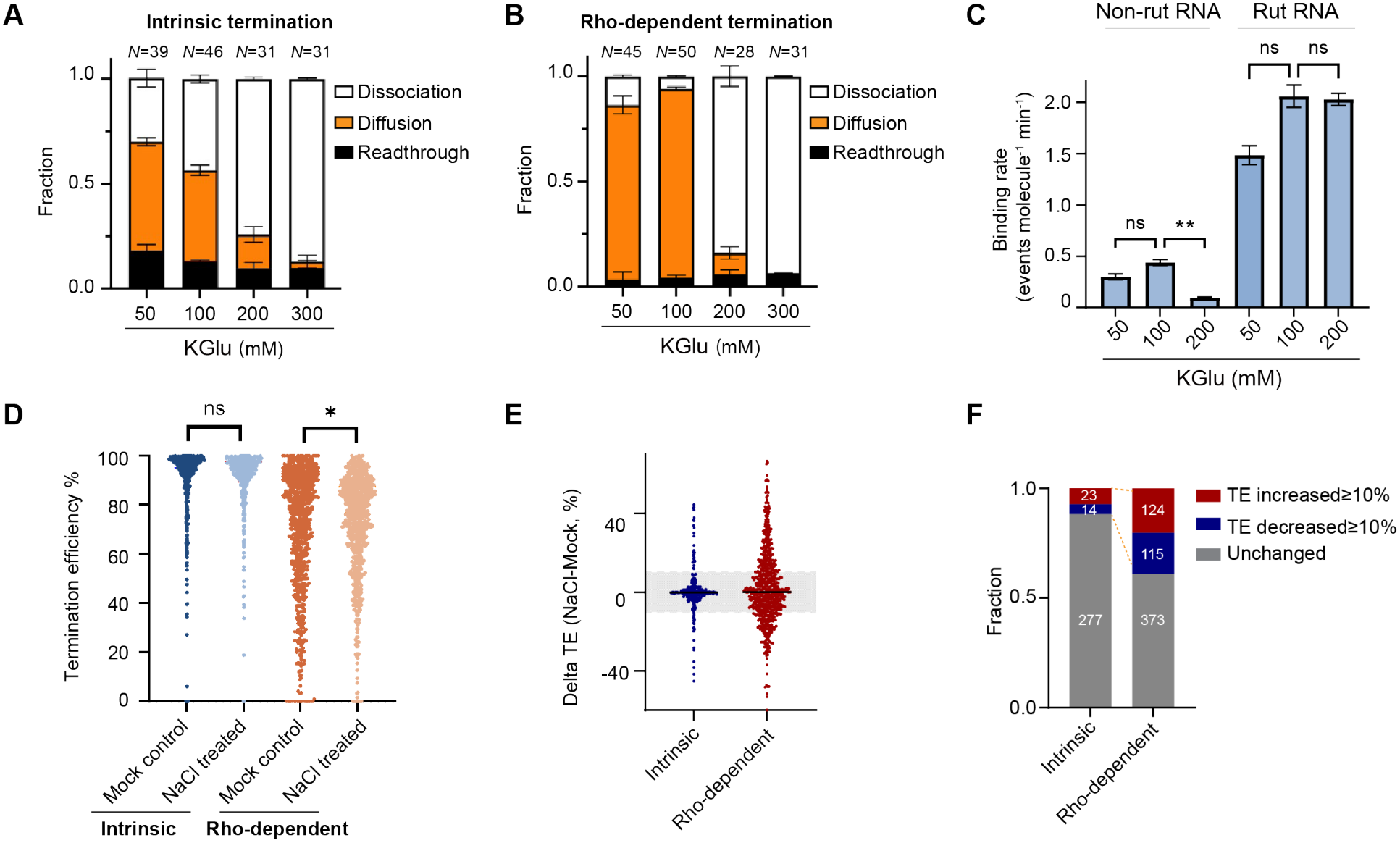
Salt-dependent modulation of RNAP dynamics and Rho targeting connects to transcription termination during osmotic stress. (**A**) Quantification of RNAP behavior following intrinsic termination in buffers containing the indicated concentrations of KGlu. Fractions of RNAP that dissociated from DNA (white), remained DNA bound and underwent diffusion after RNA release (orange), or read through the terminator (black) are shown. Numbers indicate the total number of molecules analyzed. Error bars represent mean ± SEM from two independent datasets. (**B**) Quantification of RNAP behavior following Rho-dependent termination at the C-rich rut site in buffers containing the indicated concentrations of KGlu. Fractions of RNAP that dissociated (white), remained DNA bound and underwent diffusion after RNA release (orange), or read through the termination site (black) are shown. Numbers indicate the total number of molecules analyzed. Error bars represent mean ± SEM from two independent datasets. (**C**) Rho binding rates to rut and non-rut RNAs at the indicated KGlu concentrations. Error bars represent mean ± SEM from two independent experiments. Statistical significance was assessed using Welch’s one-way ANOVA followed by Dunnett’s T3 multiple-comparisons test. (**D**) Distribution of termination efficiencies (TEs) for intrinsic and Rho-dependent terminators under mock and hyperosmotic (NaCl) conditions. Mock and NaCl conditions were compared across matched terminators using a two-sided Wilcoxon matched-pairs signed-rank test, separately for intrinsic and Rho-dependent terminators. (**E**) Distribution of changes in termination efficiency (ΔTE) for intrinsic and Rho-dependent terminators, calculated as TE_NaCl_-TE_mock_. Grey shading indicates ±10 percentage points. (**F**) Fractions of intrinsic and Rho-dependent terminators with increased TE, decreased TE, or unchanged TE following hyperosmotic treatment. Responsive terminators were defined by a ≥ 10-percentage-point change in mean TE with coverage criteria (Methods). The faction of terminators meeting these criteria for osmotic changes (increased or decreased TE) was greater for Rho-dependent than intrinsic terminators (239/612 versus 37/314; two-sided Fisher’s exact test, P<0.0001).

Previous time-resolved imaging and genome-wide RNAP occupancy studies showed that RNAP–DNA interactions are highly dynamic during osmotic stress^33,34^. Following hyperosmotic upshift, RNAP rapidly dissociates from the genome, accompanied by nucleoid condensation and redistribution of polymerases toward the nucleoid periphery; RNAP progressively reassociates with DNA during adaptation. Our single-molecule data provide a mechanistic complement to these observations: increasing ionic strength suppresses the DNA-retained diffusive state after termination, whereas lower KGlu favors RNAP retention and one-dimensional exploration. By shifting post-termination RNAP from DNA retention toward dissociation, increased ionic strength could increase the pool of free RNAP available for redistribution and subsequent reassociation with DNA. Salt-dependent control of post-termination RNAP partitioning could therefore contribute to the dynamic redistribution of the cellular RNAP pool during osmotic adaptation.

How osmotic stress affects Rho-dependent termination is less well defined. We therefore used SEnd-seq (simultaneous 5’ and 3’ end sequencing)^9^, which enables high-resolution mapping of transcript boundaries, to profile transcript ends and local transcript abundance following hyperosmotic treatment with 0.3 M NaCl^33,34^, using an LB-medium wash as a mock control. Gene ontology analysis of differentially expressed genes revealed significant enrichment of osmotic-stress-related processes following NaCl treatment^34–36^ (Fig.S7), consistent with induction of the osmotic stress response. Across the evaluated sites, intrinsic terminators showed no significant overall change in termination efficiency following hyperosmotic treatment, whereas Rho-dependent terminators exhibited a modest overall shift (Fig.6D), with both increases and decreases in termination efficiency observed at individual sites (Fig.6E and Table S3). Using an absolute difference in termination efficiency of ≥ 10-percentage-point between mock and hyperosmotic conditions, together with replicate-consistency and coverage criteria (Methods), 239 of 612 (39.1%) Rho-dependent terminators that passed quality filters met these response criteria, compared with 37 of 314 (11.8%) intrinsic terminators (Fig.6F). Thus, Rho-dependent termination showed a more pronounced locus-specific response to osmotic stress than intrinsic termination.

## DISCUSSION

Our study identifies the ionic environment as a key determinant of RNAP behavior following transcription termination. By directly visualizing individual transcription events, we show that post-termination RNAP diffusion is not an obligatory outcome of termination, but a condition-dependent state strongly influenced by salt composition. KGlu promotes RNAP retention and one-dimensional diffusion on DNA following both intrinsic and Rho-dependent termination, whereas KCl favors dissociation. Consistent with this behavior, KGlu enhances nonspecific binding and diffusion of core RNAP on DNA without substantially affecting promoter-specific binding by RNAP holoenzyme or transcription elongation. We therefore propose that salt-dependent stabilization of core RNAP-DNA interactions biases RNAP toward DNA retention and diffusion after RNA release.

This framework helps reconcile the discrepancy in previous single-molecule observations of RNAP behavior after termination. Our results indicate that dissociation and diffusion can represent alternative post-termination states selected by the physicochemical environment. This distinction may be important in vivo because a substantial fraction of bacterial RNAP is not productively elongating and can associate nonspecifically with the nucleoid^37–40^. Modulation of post-termination RNAP-DNA association could therefore influence the partitioning of RNAP between DNA-associated and freely diffusing pools and thereby affect its availability for subsequent rounds of transcription.

In parallel, we find that KGlu reshapes Rho-dependent termination by relaxing substrate selectivity and enhancing termination under our in vitro conditions, consistent with earlier biochemical evidence that KGlu stimulates Rho activity^41,42^. Although *E. coli* rut elements are often characterized by YC-rich sequences with a U/C > G bias^43,44^, no strict consensus sequence defines a functional Rho-loading site. Rho can retain partial helicase activity when canonical rut sites are occluded^45^, and only a subset of Rho-dependent termination strictly requires stable rut-mediated binding^46,47^. Our direct binding measurements extend this view by showing that KGlu markedly increases stable Rho engagement with non-rut RNA while preserving preferential binding to rut RNA. Thus, ionic condition may provide an additional physicochemical parameter that tunes the stringency, rather than abolishes the sequence preference, of Rho-RNA recognition.

The concentration dependence of these effects provides a potential connection to osmotic adaptation. Potassium and glutamate accumulate rapidly following hyperosmotic upshift and subsequently decline as cells adapt^27–31^. In our experiments, low-to-moderate KGlu favors post-termination RNAP diffusion and relaxed Rho targeting, whereas higher KGlu suppresses RNAP diffusion and Rho binding to non-rut RNA. For RNAP, this behavior is consistent with previous in vivo observations that RNAP rapidly redistributes following hyperosmotic shock and subsequently reassociates with the nucleoid during adaptation^33,34^. Our results therefore provide a potential mechanism by which dynamic changes in intracellular ionic conditions influence RNAP-DNA association and contribute to RNAP redistribution during osmotic stress.

Our SEnd-seq analysis shows that hyperosmotic treatment produced a modest overall shift in Rho-dependent termination efficiency but not intrinsic termination, accompanied by greater locus-specific changes in both directions. These findings suggest that Rho-dependent termination may be particularly responsive to changes associated with osmotic stress. However, putative rut-like sequence features did not distinguish Rho-dependent terminators with increased, decreased, or unchanged termination efficiency, with rut-like signatures occurring at similar frequencies across the three groups (Fig.S8 and Table S4). Thus, although KGlu concentration modulates the stringency of Rho-RNA engagement in vitro, rut-like sequence features do not predict the direction of Rho-dependent termination responses to osmotic stress in vivo. This complexity likely reflects the multiple determinants of Rho-dependent termination in vivo. Functional rut elements are degenerate and difficult to identify from sequence alone, and the position of Rho loading need not correspond directly to the upstream region of the RNA 3’ ends detected by SEnd-seq. Moreover, RNA structure, transcriptional pausing, NusG, and ribosome occupancy can all influence Rho access to nascent RNA and its ability to terminate transcription. We therefore favor a model in which ionic conditions modulate the permissiveness of Rho-RNA engagement, while local RNA and transcriptional context determine the outcome at individual loci.

The sensitivity of RNAP and Rho to their ionic environment may have broader physiological consequences. Rho is a multifunctional factor that contributes to silencing horizontally acquired genes and antisense transcription^48,49^, resolving transcription-replication conflicts^50^, and suppressing R-loop formation to maintain genome stability^51^. Its activity is also linked to bacterial fitness and environmental adaptation^52,53^ and can be modulated by stress-associated factors such as YihE and Rof^54–56^. Likewise, the RNAP recycling factor RapA, which remodels post-termination complexes, contributes to cellular fitness under stress^24,57,58^. These observations underscore the importance of regulating RNAP fate and Rho activity during environmental adaptation. Our findings add the intracellular ionic environment to this regulatory framework, suggesting that changes in the physicochemical state of the cytoplasm can act directly on RNAP-DNA and Rho-RNA interactions.

Together, our results support a model in which changes in ionic conditions, exemplified here by KGlu, tune two aspects of transcription termination (Fig.7): RNAP fate after RNA release and Rho engagement with nascent RNA. By modulating whether RNAP dissociates or remains DNA bound and by tuning the stringency of Rho-RNA engagement, changes in the intracellular ionic environment may reshape termination outcomes and contribute to transcriptional reprogramming during stress adaptation. Our conclusions are based primarily on single-molecule experiments under defined buffer conditions, which enable precise manipulation of ionic conditions but do not fully recapitulate the complexity and dynamics of the intracellular environment. Thus, the ionic conditions that favor specific RNAP and Rho behaviors in vitro may not directly correspond to those experienced by these factors in vivo. Other stress-responsive features, including DNA topology and supercoiling, may contribute to changes in RNAP behavior and termination. Future integration of single-molecule measurements with live-cell imaging, nascent-transcription profiling, and direct mapping of Rho occupancy will be important for defining how ionic conditions reshape transcription.

**Fig. 7:**
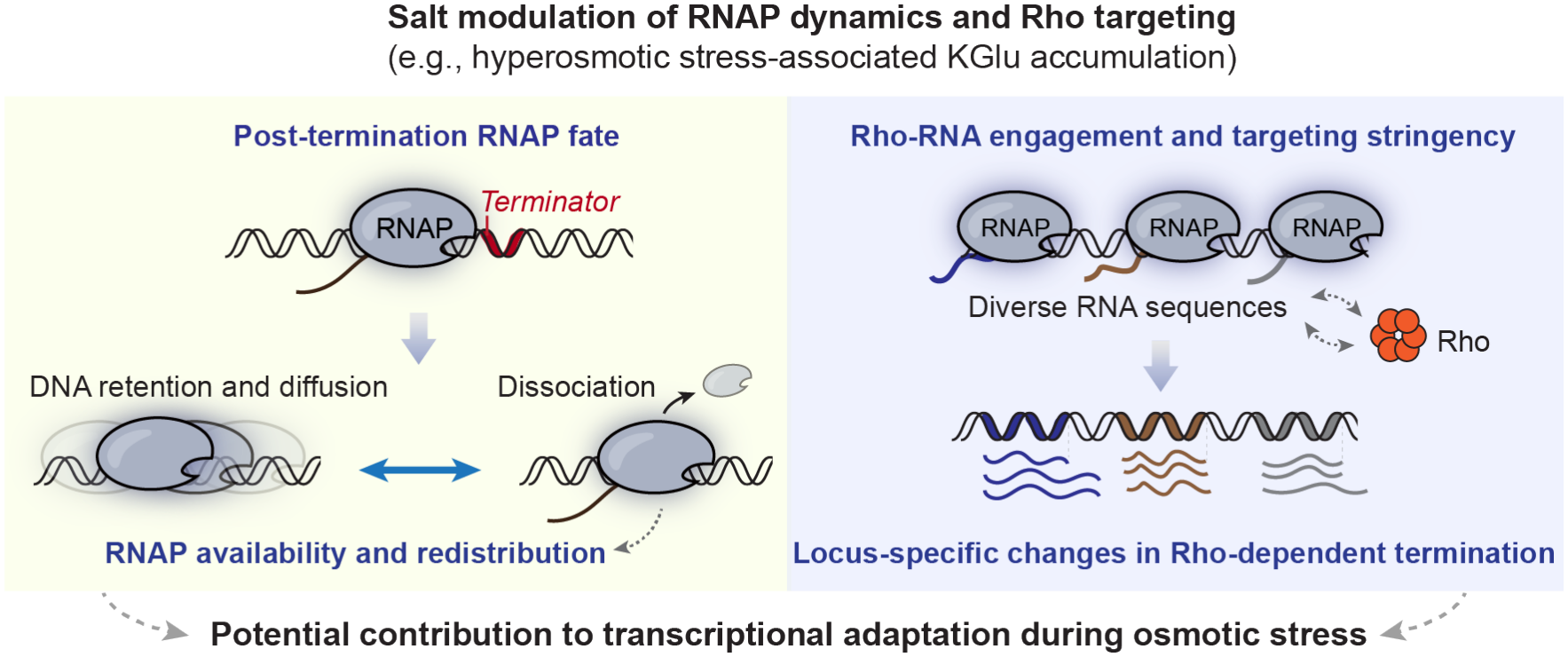
Model for salt modulation of RNAP dynamics and Rho targeting during osmotic stress. Changes in the intracellular ionic environment associated with hyperosmotic stress may modulate two aspects of transcription termination: RNAP-DNA interactions, thereby influencing whether RNAP remains DNA bound and undergoes post-termination diffusion or dissociates following RNA release, with potential consequences for RNAP availability and redistribution; and Rho-RNA engagement and targeting stringency across diverse nascent RNA sequences, potentially contributing to the locus-specific changes in Rho-dependent termination observed during osmotic stress. Together, these findings support a model in which the intracellular ionic environment provides a physicochemical regulatory layer that modulates transcription machinery and may contribute to transcriptional adaptation during osmotic stress.

## Acknowledgements

We thank Shixin Liu (Rockefeller University) for critical reading and valuable suggestions on the manuscript. This work was supported by National Natural Science Foundation of China (32571498 to L.W., 32570205 to X.J.), Shenzhen Science and Technology Program (JCYJ20250604144322031), Guangdong Basic and Applied Basic Research Foundation (2026A1515011828) and Guangdong Innovative and Entrepreneurial Research Team Program (2023ZT10Y013) to L.W.

## Author contributions

L.W. conceived and supervised the project. C.L. and L.Y. performed experiments and data analysis. C.W. and Z.L. wrote scripts for single-molecule data analysis. X.J. performed and analyzed the SEnd-seq data. L.W. and X.J. wrote the manuscript with inputs from all authors.

## Conflict of interest

The authors declare no competing interests.

## Data and code availability

Custom scripts used for single-molecule data analysis were deposited on GitHub and publicly available (https://github.com/Wanglab-SUSTech?tab=repositories). The previously published SEnd-seq dataset used for TTS annotation and classification is available in the Gene Expression Omnibus (GEO) under accession GSE117737. The accession information for the SEnd-seq data generated in this study will be provided once available. Requests for reagents, plasmids and further information should be directed to the lead contact, Ling Wang.

## Supplementary information

Supplementary includes eight figures and four tables.

## Materials and Methods

### Bacterial strains and growth conditions

*Escherichia coli* DH5*α* was used for plasmid construction and propagation, and *E. coli* BL21 (DE3) was used for recombinant protein expression. Cells were grown in LB medium containing 100 μg/mL ampicillin or 50 μg/mL kanamycin as necessary.

### DNA substrate preparation

DNA templates were derived from plasmid pLW83^10^, which contains a T7A1 promoter, a transcription stall site at +39, a cassette comprising seven tandem repeats of a 21-bp sequence (5’-AGACACCACAGACCACACACA-3’), a λ tR′ intrinsic terminator, and a unique XbaI restriction site. XbaI digestion linearizes the plasmid to generate a DNA substrate in which the transcription unit is flanked by two asymmetric DNA handles. To generate template 1, used for intrinsic-termination experiments in Fig.1, a 28-bp fragment containing the T7Te terminator (5’-GGCTCACCTTCGGGTGGGCCTTTCTGCG -3’; Tsingke) was inserted upstream of the λ tR′ terminator using the ClonExpress Ultra One Step Cloning Kit (Vazyme), yielding plasmid pYL31. To generate the Rho-dependent template, a 129-bp fragment containing the λ tR1 terminator (Table S1) was synthesized and substituted for the λ tR′ intrinsic terminator in pLW83, yielding plasmid pCY1 (template 2; Fig.2). Deletion of the seven tandem repeats from pCY1 generated pYL6 (template 3; Fig.3). Four tandem repeats of the C-rich sequence were inserted into pYL6 in replace of the λ tR1 terminator to generate pYL7 (template 5; Fig.S4).

For optical trapping experiments, plasmids pYL31, pCY1, and pYL6 were linearized with XbaI to generate 5’ overhangs, which were filled in with 5’→3’ exonuclease-deficient DNA polymerase I Klenow fragment (New England BioLabs) to introduce terminal biotin modifications. Linearized plasmid DNA (10 nM) was incubated with 16 μM each dGTP, biotin-14-dATP, biotin-11-dUTP, and biotin-14-dCTP (Thermo Fisher), together with 10 U Klenow fragment in 1x NEB2 buffer for 15 min at room temperature. Reactions were quenched with 10 mM EDTA and heat-inactivated at 75 °C for 20 min. Biotinylated DNA was purified by ethanol precipitation, washed with 75% ethanol, air-dried, resuspended in TE buffer (10 mM Tris-HCl, pH 8.0, 1 mM EDTA), and stored at −20°C.

For bulk transcription experiments, DNA templates 4-6 used in Fig.S4 were PCR-amplified from the corresponding plasmids pYL6, pYL7, and pCY1, respectively, using universal primers (LW8F: 5’-AACGCCAGCAACGCGGCCTTTTTACGGTTC; CY8R: 5’-GACTAGTCAGGATGATGGTGATGAGGCATTATGCTCGCAGAGA), which anneal within the DNA-handle regions.

### Protein purification and fluorescent labeling

A 12-residue S6 peptide tag (GDSLSWLLRLLN) was introduced at the C-terminus of the RNAP β′ subunit for site-specific fluorescent labeling. S6-RNAP was expressed and purified as described previously for wild-type RNAP^59^. Purified S6-RNAP was incubated with Sfp synthase and Cy3-CoA at a molar ratio of 1:2:5 in the presence of 10 mM MgCl_2_ for 2h at room temperature. Unreacted dye and Sfp synthase were removed by size-exclusion chromatography on a Superdex 200 column (Cytiva). Cy3-labeled RNAP was aliquoted, flash-frozen, and stored at −80 °C.

The Rho coding sequence was cloned into pET28b and expressed in *E. coli* BL21 (DE3). Cells were grown in 2 L LB medium containing 20 μg/mL kanamycin at 37 °C to OD_600_ ≈ 0.8, and protein expression was induced with 0.5 mM IPTG for 2h at 37 °C. Cells were harvested at 3,000 × g for 15 min at 4 °C, resuspended in lysis buffer (20 mM Tris-HCl pH 7.5, 200 mM NaCl, 1 mM EDTA, and 1 mM β-mercaptoethanol), and disrupted using a high-pressure homogenizer (600 bar, three cycles) at 4 °C. Cell debris was removed by centrifugation at 15,000 × g for 20 min at 4 °C. The clarified lysate was applied to a 5mL Ni-affinity column, washed with 20–100 mM imidazole in 20 mM Tris-HCl pH 7.5, and 200 mM NaCl, and Rho was eluted with 200 mM imidazole in the same buffer. Rho was further purified using a 5 mL HiTrap Heparin HP column (Cytiva). Rho-containing fractions were pooled and concentrated using a 10 kDa molecular-weight-cutoff concentrator. Purified Rho was labeled with Cy5 maleimide (Thermo Fisher) at a 1:1.5 protein:dye molar ratio through its single cysteine residue, Cys202. Free dye was removed by size-exclusion chromatography. Cy5-Rho was aliquoted, flash-frozen, and stored at −80 °C.

### Bulk transcription assay

Bulk transcription reactions were performed in a final volume of 20 μL containing 0.5 μg DNA template, 1 μM *E. coli* RNAP holoenzyme, 4 μL 5× reaction buffer (New England Biolabs), 0.5 μL RNaseOUT Inhibitor (Thermo Fisher), and nuclease-free water. Reaction mixtures were preincubated at 37 °C for 10 min, and transcription was initiated by adding 2 μL of a 25 mM ribonucleotide mix (Beyotime). After incubation at 37 °C for 15 min, DNA templates were digested with 0.5 μL TURBO DNase (Thermo Fisher) for 10 min, followed by treatment with 0.5 μL Proteinase K (Thermo Fisher) for 10 min. Samples were mixed with 2× RNA loading buffer (Sangon), separated on 2% agarose gels in 1× TAE buffer, stained with SYBR Gold (Thermo Fisher), and imaged using a Tanon gel-imaging system. Band intensities were quantified using Image J. For Rho-dependent termination assays, Rho was added to a final concentration of 400 nM and incubated for 2 min before transcription initiation. Readthrough frequency was calculated from the relative intensity of the readthrough product, and termination efficiency was calculated as 1 − readthrough frequency.

### Correlative fluorescence-optical tweezers single-molecule assays

#### Assembly of stalled elongation complex

Cy3-labeled *E. coli* RNAP core enzyme was incubated with σ^70^ at a 1:3 molar ratio for 2h on ice to reconstitute RNAP holoenzyme. Biotinylated DNA (200 ng), RNAP holoenzyme (100 nM), and 0.5 μl RNaseOUT Inhibitor were combined in a 20 μl reaction containing transcription buffer (25 mM Tris-HCl pH 7.5, 150 mM KCl, 10 mM MgCl_2_, 1 mM DTT) and incubated at 37 °C for 10 min. Transcription was initiated by adding 50 μM ApU dinucleotide (TriLink) and 150 μM each ATP, UTP and GTP (New England Biolabs), followed by incubation at 37 °C for 10 min. An AlexaFluor 488-labeled DNA probe (5’-TCCATTCCACTTCAACTCTCATA-3’, Tsingke) complementary to the nascent RNA upstream of the stall site and heparin (Sigma-Aldrich) were added to final concentrations of 125 nM and 100 μg/ml, respectively, followed by incubation for an additional 5 min at 37 °C. The resulting stalled elongation complexes were diluted with 500 μl transcription buffer before loading into the microfluidic flow cell.

#### Single-molecule data collection

Single-molecule measurements were performed at room temperature using a LUMICKS C-Trap instrument. Microfluidic flow cells were passivated by sequentially incubation with 0.1% (w/v) BSA and 0.5% (w/v) Pluronic F127 (Sigma-Aldrich) in PBS for 10 min each. Laminar-flow channels contained 2.14 μm streptavidin-coated polystyrene beads (Spherotech; channel 1), pre-stalled elongation complexes assembled on biotinylated DNA (channel 2), imaging buffer (channel 3), and imaging buffer supplemented with 1 mM each NTP (channel 4). Imaging buffer consisted of transcription buffer supplemented with an oxygen-scavenging system (10 nM protocatechuate-3,4-dioxygenase and 2.5 mM protocatechuic acid) and a triplet-state quenching cocktail (1 mM cyclooctatetraene, 1 mM 4-nitrobenzyl alcohol, and 1 mM Trolox; Sigma-Aldrich). Unless otherwise indicated, transcription buffer contained 25 mM Tris-HCl pH 7.5, 10 mM MgCl_2_, 1 mM DTT, and 100 mM KCl, KGlu, KOAc, or NaCl. A single DNA molecule was tethered between two optically trapped streptavidin-coated beads and maintained at 5 pN. The tether was transferred to channel 3 and scanned using 488- and 532-nm excitation to verify the presence of a stalled elongation complex. Tethers lacking either the Cy3-RNAP or AlexaFluor 488-RNA-probe signal were excluded. Valid tethers were transferred to channel 4 to resume transcription. For Rho-dependent termination experiments, channel 4 additionally contained 33 nM Cy5-labeled Rho. For the experiments shown in Fig.5 and Fig.S6, naked DNA rather than pre-stalled elongation complexes was introduced into channel 4 containing 3 nM Cy3-labeled RNAP core enzyme or reconstituted RNAP holoenzyme, respectively. Kymographs were acquired by confocal line scanning through the centers of the two beads at 0.15 s per line (0.1 ms pixel dwell time) using Bluelake software (LUMICKS).

#### Single-molecule trajectory and diffusion analysis

Kymographs were processed using an in-house Python graphical interface (KymoTracker, https://github.com/Wanglab-SUSTech?tab=repositories) based on the lumicks.pylake library (https://github.com/lumicks/pylake). Time–position trajectories of Cy3-RNAP were extracted using the greedy tracking algorithm implemented in pylake. Typical tracking parameters were a photon-count threshold of 1, line width of 5 pixels, temporal search window of 8 frames, and minimum trajectory length of 20 frames. Parameters were adjusted when necessary to accommodate differences in signal quality. Reconstructed trajectories were smoothed by adjacent averaging over a 20-point sliding window in OriginLab. Trajectories were aligned to the initial stalled-RNAP position, and distances were converted from nanometers to base pairs using 0.34 nm/bp. Instantaneous elongation velocities were calculated by local linear regression using a 30-point sliding window centered on each localization. The slope of the first-order polynomial fit was assigned to the central time point. Instantaneous velocities from all qualifying molecules were pooled, displayed as histograms, and fit with a single Gaussian function in OriginLab.

For RNAP molecules undergoing rapid one-dimensional diffusion, inter-frame displacement occasionally exceeded the spatial search radius, resulting in discontinuities in automatically reconstructed trajectories. User-defined regions of interest (ROIs) were therefore used to constrain trajectory searches, and tracking parameters were adjusted as required to recover diffusive trajectories. Mean-squared displacement (MSD) analysis was performed on trajectory segments exhibiting diffusive behavior using routines implemented in lumicks.pylake. Trajectories were divided into 50s segments, and the first 30 % of each MSD curve was fit by linear least-squares regression to the one-dimensional Brownian-diffusion model:

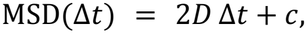

where *D* is the one-dimensional diffusion coefficient and *c* accounts for static and dynamic localization errors. Trajectories with poor linear fits (*R*² < 0.9) were excluded. Diffusion coefficients were converted from μm² s⁻¹ to bp² s⁻¹, pooled across qualifying trajectories, and fit with a lognormal distribution to characterize the population-level diffusion coefficient.

### TIRF-based single-molecule Rho-RNA binding assays

Single-molecule Rho-RNA binding experiments were performed at room temperature using an objective-type total-internal-reflection fluorescence microscope (Nikon ECLIPSE Ti2-E). Glass slides and coverslips were cleaned by sonication in acetone and 1 M KOH, followed by plasma cleaning and silanization with 2% 3-aminopropyltriethoxysilane (Sigma-Aldrich) in acetone. Surfaces were passivated with a mixture of mPEG and biotin-PEG (Laysan Bio). Flow chambers were incubated with 50 μL of 0.2 mg/ml streptavidin (Thermo Fisher) for 5 min and washed with 100 μL T50 buffer (10 mM Tris-HCl, pH 7.5, and 50 mM NaCl). Cy3-labeled rut or non-rut RNA was annealed to a biotinylated DNA handle (Table S1) and immobilized through biotin-streptavidin linkage. Imaging buffer consisted of standard transcription buffer containing the indicated salt and supplemented with the oxygen-scavenging system describe above. Movies were acquired using NIS-Elements software (Nikon) at 50 ms per frame for 2500 frames. Cy5-labeled Rho (50 nM) was introduced 10 s after acquisition began. Fluorescence emission was spectrally separated using an image splitter (CAIRN) and recorded simultaneously using two CMOS cameras (Hamamatsu).

Colocalized single-molecule fluorescence-time trajectories were extracted using NIS-Elements and inspected using custom Python scripts. Rho-binding events were identified using a fluorescence-intensity threshold. Waiting times between binding events and residence times of individual binding events were extracted and analyzed in OriginLab. Waiting-time distributions were fit with a single-exponential function, whereas residence-time distributions were fit with a double-exponential function as described in the main text and Fig.S5. Binding rates were calculated as the total number of observed binding events divided by the number of RNA molecules and the observation time.

### SEnd-seq analysis of transcription termination

#### Hyperosmotic treatment and RNA collection

*Escherichia coli* K-12 cells were grown in Luria-Bertani (LB) medium containing 10 g/L NaCl at 37 °C with shaking to mid-log phase (OD600=0.6-0.8). Cells were harvested by centrifugation at 4000 x g for 3 min at room temperature, and the supernatant was immediately removed. Cell pellets were resuspended in either fresh LB medium (mock control) or LB medium supplemented with an additional 0.3 M NaCl (hyperosmotic treatment). Both media were prewarmed to 37 °C. Following incubation at 37 °C with shaking for 5 min, 5 ml of guanidinium thiocyanate (GTC) buffer was added directly to each cell suspension to rapidly quench RNA metabolism. Two independent biological replicates were collected for each condition. RNA extraction and SEnd-seq library preparation were performed as described previously^60^.

#### Identification and quantification of transcription termination sites

Analysis was based on 1567 transcription termination sites (TTSs) previously identified in our published SEnd-seq dataset (GEO: GSE117737)^9^, retaining their original classifications as intrinsic or Rho-dependent terminators. Termination efficiency (TE) was determined using the same definitions as previously described^9^. After filtering insufficient transcript coverage, 612 Rho-dependent and 314 intrinsic terminators were retained for subsequent analysis.

For each retained TTS, TE was determined independently for each biological replicate. The change in termination efficiency (ΔTE) was calculated as the difference between the mean TE under hyperosmotic and mock conditions (TE_NaCl_-TE_mock_) and expressed in percentage points. A TTS was classified as having increased TE when ΔTE was ≥10 percentage points and both NaCl-treated replicates had higher TE values than both mock replicates. Conversely, a TTS was classified as having decreased TE when ΔTE was ≤ −10 percentage points and both NaCl-treated replicates had lower TE values than both mock replicates. All remaining sites were classified as not meeting the response criteria. Thus, classification required both a minimum absolute change of 10 percentage points and complete separation of replicate TE values between conditions; no per-site *P*-value or false-discovery-rate threshold was used.

#### Gene ontology analysis

Strand-specific mean RNA coverage of coding genes was normalized by mapped-pair counts across samples. NaCl-treated and mock samples, each comprising two biological replicates, were compared using two-sided Welch’s *t*-tests on log₂ (normalized coverage + 1). Genes with a nominal *P* < 0.05 and an absolute difference in mean log₂-transformed expression of ≥log₂ (1.5) between conditions were selected for exploratory gene ontology (GO) enrichment analysis, with genes showing increased and decreased expression analyzed separately. GO biological process annotations were obtained from the *E. coli* gene-to-GO annotation set and the GO ontology release dated June 15, 2026^61^. Annotations carrying the “NOT” qualifier and obsolete GO terms were excluded. Positive annotations were propagated to ancestor terms through *is_a* and *part_of* relationships. Enrichment was assessed using one-sided hypergeometric tests, with the 3109 assayed genes containing GO-annotations used as the background set. GO terms containing 5–500 genes in the background set were tested. Benjamini–Hochberg correction was applied jointly across all tested terms and both expression directions, including tests with zero overlap. Terms with an adjusted *P* < 0.10 were considered enriched. Sensitivity to normalization was assessed by repeating the analysis using total chromosomal RNA for normalization.

#### Analysis of upstream rut-like sequence features

For each Rho-dependent TTS that passed the quality filters described above, the 100-nt sequence immediately upstream of the annotated TTS was extracted from the *E. coli* K-12 MG1655 reference genome (NC_000913.3) in the transcriptional orientation. Nucleotide composition was calculated for each sequence as the fraction of A, T, C, and G nucleotides, and the C/G ratio was calculated from the corresponding nucleotide counts. The numbers of TC and CC dinucleotides within each 100-nt upstream sequence were also counted. To provide an operational sequence-based classification of C-rich rut-like regions, upstream sequences were classified as rut-like when they simultaneously contained >25% C, a C/G ratio >1, and >6 TC or CC dinucleotides. Sequences not satisfying all three criteria were classified as not meeting the rut-like criteria. Because functional Rho-loading regions are degenerate and context dependent, these sequence-based classifications were used as operational rut-like sequence categories rather than direct assignments of functional Rho-loading sites. Rho-dependent TTSs were grouped according to their response to hyperosmotic treatment as TE increased, TE decreased, or unchanged, using the termination-efficiency criteria described above.

### Quantification and statistical analysis

Numbers of molecules, trajectories, or binding events analyzed are indicated in the corresponding figure legends. Unless otherwise stated, data are presented as mean ± SEM from independent experiments. Statistical analyses were performed using GraphPad Prism. For single-molecule measurements involving multiple experimental conditions, statistical significance was assessed using Welch’s one-way ANOVA followed by Dunnett’s T3 multiple-comparisons test, as indicated in the corresponding figure legends. Termination efficiencies measured at the same TTS under mock and hyperosmotic conditions were treated as paired observations and compared using the two-sided Wilcoxon matched-pairs signed-rank test, separately for intrinsic and Rho-dependent terminators. The proportions of intrinsic and Rho-dependent terminators meeting the predefined criteria for osmotic change were compared using a two-sided Fisher’s exact test. Classification was based on the predefined effect-size, replicate-consistency, and coverage criteria described above. Exact *P* values are reported where appropriate; ns, not significant, and *P* < 0.05 was considered statistically significant.

## Notes

### Competing Interest Statement

The authors have declared no competing interest.

