## Supplementary for "Salt modulates RNA polymerase post-termination dynamics and Rho targeting during osmotic adaptation"

### SUPPLEMENTAL FIGURES AND TABLES

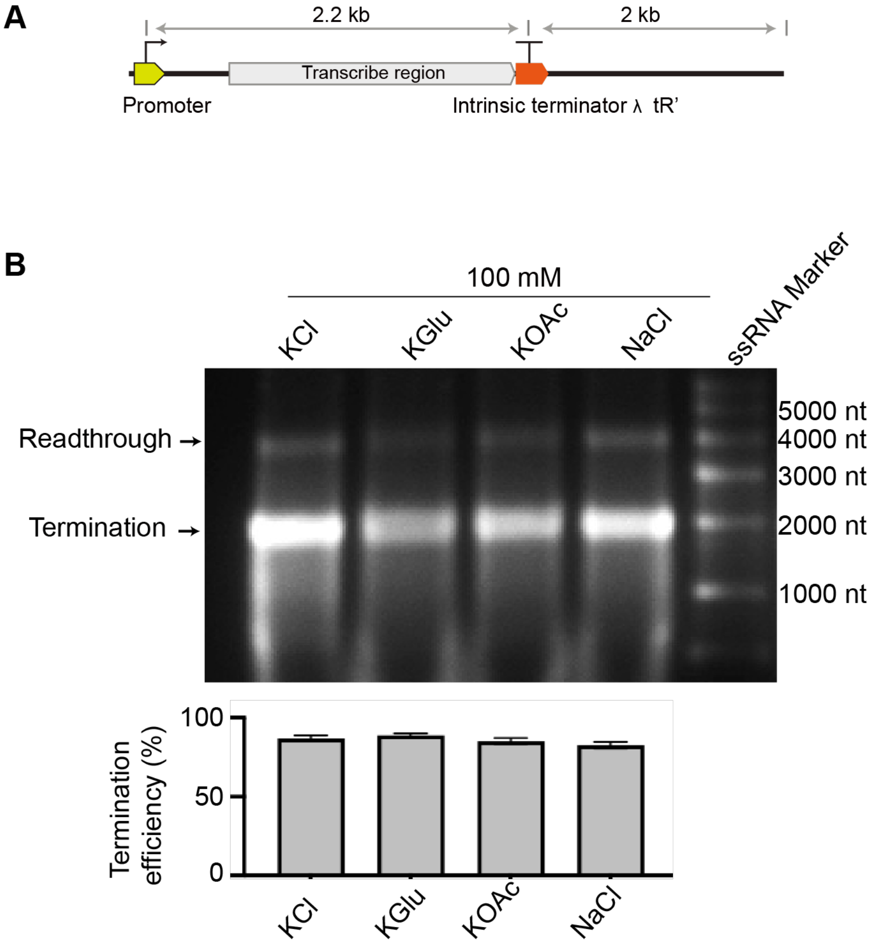

**Figure S1. Bulk transcription analysis of intrinsic termination.**

(**A**) Schematic of the DNA template used for bulk transcription, containing the λ tR' intrinsic terminator approximately 2 kb downstream of the T7A1 promoter.

(**B**) Agarose gel analysis of RNA products generated in the indicated buffers and corresponding termination efficiencies quantified from band intensities. Error bars represent mean ± SEM from two independent experiments.

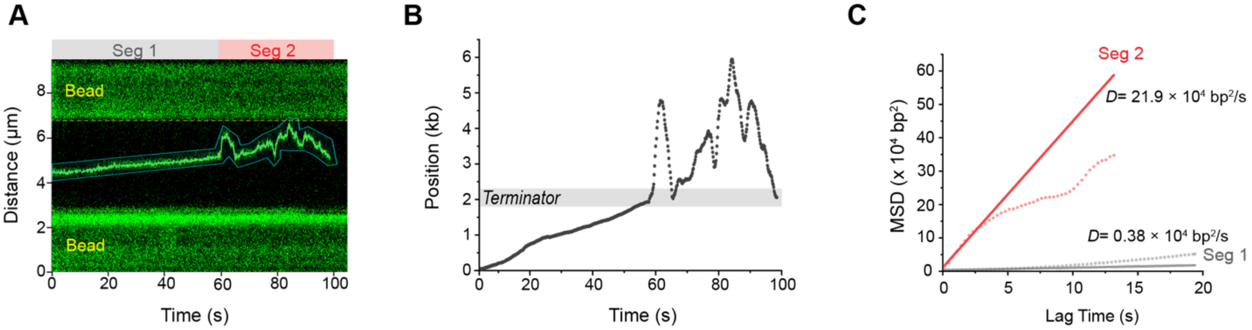

**Figure S2. Analysis pipeline for mean-squared displacement analysis of post-termination RNAP diffusion.**

(**A**) Representative kymograph showing directional RNAP movement during transcription elongation followed by bidirectional one-dimensional diffusion after termination. RNAP trajectories (green) were extracted using Python-based scripts within user-defined regions of interest (ROI; blue), allowing elongating and diffusive RNAP movements to be tracked using the same parameters. See Methods for details.

(**B**) RNAP trajectory extracted from the kymograph in (A). RNAP positions were converted from μm to base pairs and normalized relative to the promoter position, defined as 0 bp. The grey region indicates the position of the λ tR' intrinsic terminator (2000 ± 250 bp).

(**C**) Mean-squared displacement (MSD) analysis of the trajectory shown in (A, B). Linear regression of the MSD plot yielded a one-dimensional diffusion coefficient (D) of $21.9 \times 10^4$ $bp^2/s$ for diffusive segment (segment 2). The directional elongation segment (segment 1) is shown as a non-diffusive control.

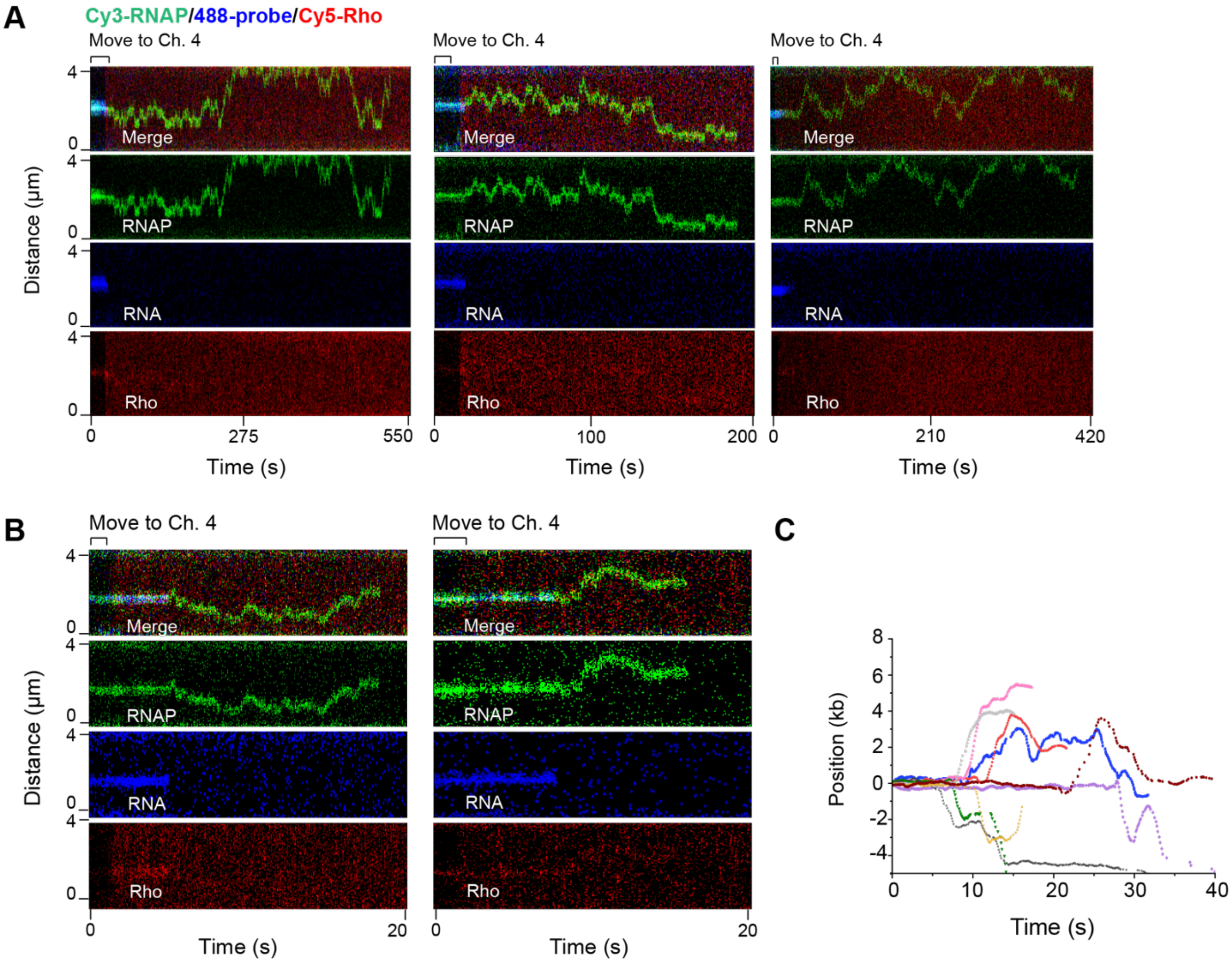

**Figure S3. Representative examples of RNAP diffusion following Rho-dependent termination.**

(**A, B**) Representative kymographs showing RNAP diffusion after Rho-mediated RNA release in KGlu (A) and KCl (B) buffers.

(**C**) Representative trajectories of post-termination RNAP diffusion in KCl buffer.

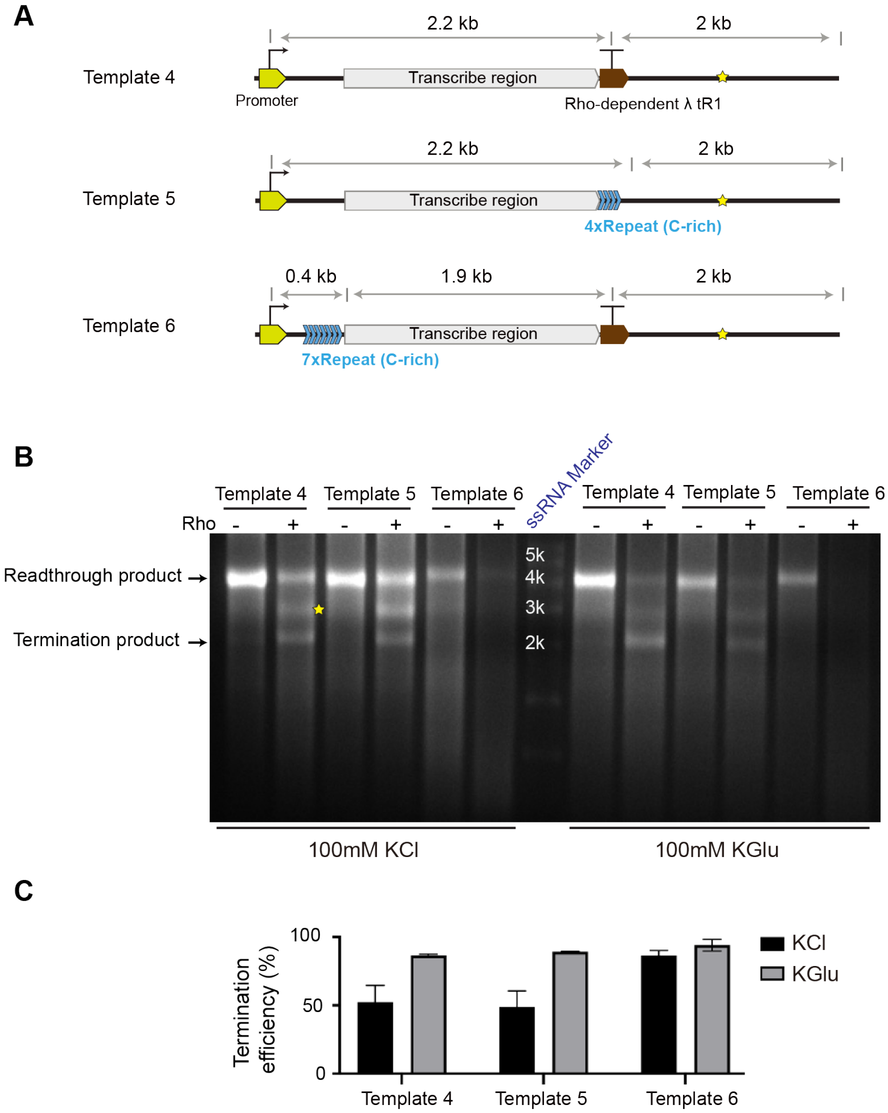

**Figure S4. Bulk transcription analysis of Rho-dependent termination.**

(**A**) Schematics of the DNA templates used for bulk transcription. Template 4 contains the Rho-dependent λ tR1 terminator approximately 2 kb downstream of the T7A1 promoter. Template 5 contains a C-rich sequence approximately 2 kb downstream of the T7A1 promoter. Template 6 contains a C-rich sequence positioned adjacent to the promoter.

(**B**) Agarose gel analysis of RNA products generated in the indicated buffers in the absence or presence of Rho. The expected readthrough product (~4 knt) and termination (~2 knt) products are indicated by black arrows. An additional band (~3 knt; yellow asterisk) likely arises from termination associated with a putative C-rich sequence within the DNA-handle region.

(**C**) Quantification of termination efficiencies from RNA band intensities. Readthrough frequency was calculated from the relative intensity of the readthrough product, and termination frequency was calculated as 1 − readthrough frequency. Error bars represent mean ± SEM from two independent experiments.

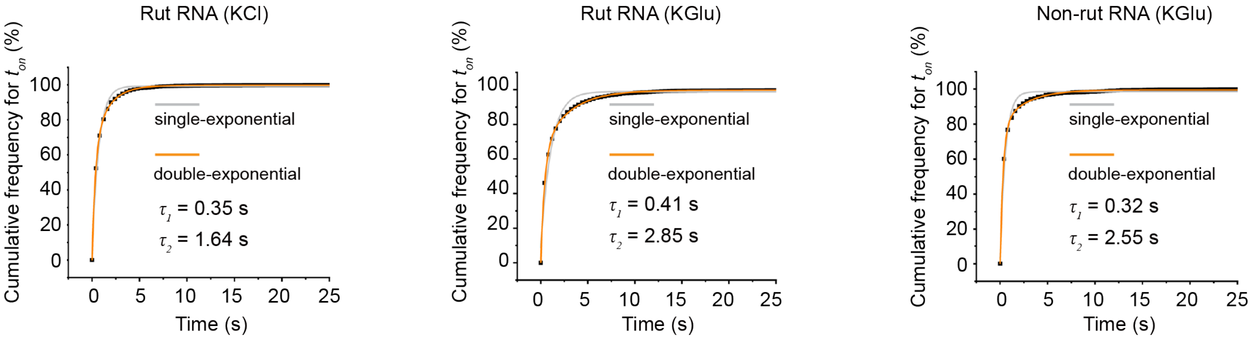

**Figure S5. Rho residence-time distributions on RNA.**

Cumulative distributions of Rho residence times ($t_{on}$) under the indicated conditions. Distributions were fit with either a single-exponential function (grey; poor fit) or a double-exponential function (orange). Numbers of binding events were 6687, 6726, and 2130 for rut RNA in KCl, rut RNA in KGlu, and non-rut RNA in KGlu, respectively. Derived time constants for the fast ($\tau_1$) and slow ($\tau_2$) components of the double-exponential fits are indicated.

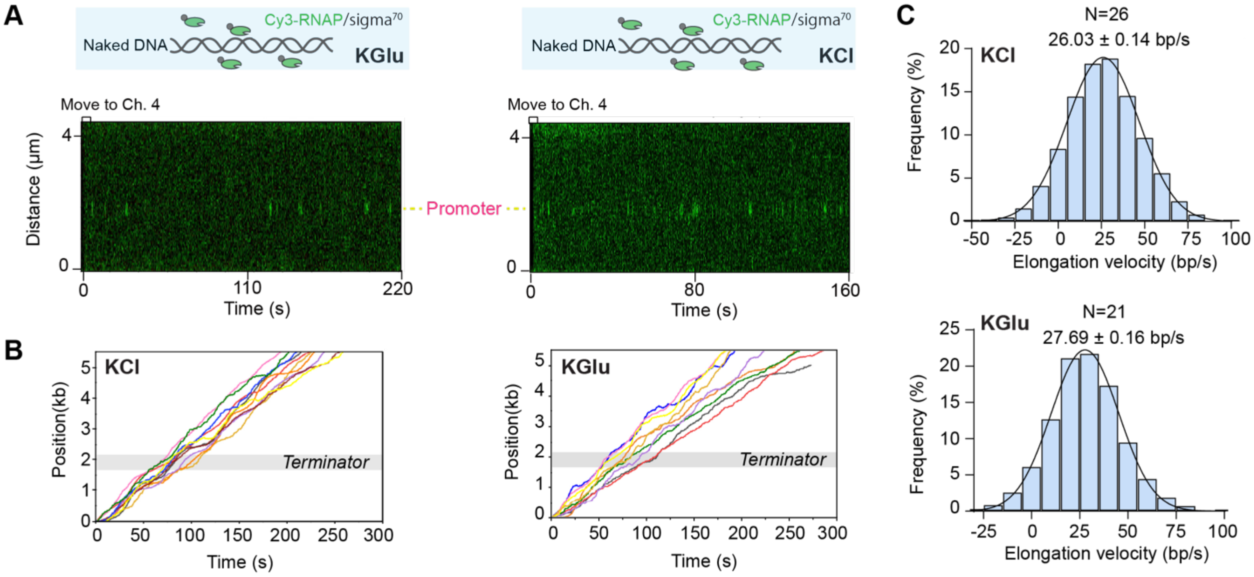

**Figure S6. Promoter-specific recognition and transcription elongation are preserved in KCl and KGlu.**

(**A**) Representative kymographs showing promoter-specific binding by RNAP holoenzyme, composed of Cy3-labeled RNAP and $\sigma^{70}$, in KGlu (left) and KCl (right) buffers. The promoter position is indicated.

(**B**) Representative trajectories of RNAP transcription on template 3 in the absence of Rho in KCl (left) and KGlu (right) buffers. The grey region indicates the position of the λ tR1 Rho-dependent terminator (1900 ± 250 bp).

(**C**) Distributions of instantaneous elongation velocities from RNAP trajectories in KCl and KGlu buffers. A total of 26 and 21 trajectories were analyzed in KCl and KGlu, respectively. Distributions were fit with a single Gaussian function (black), and derived mean velocities ± SEM are indicated.

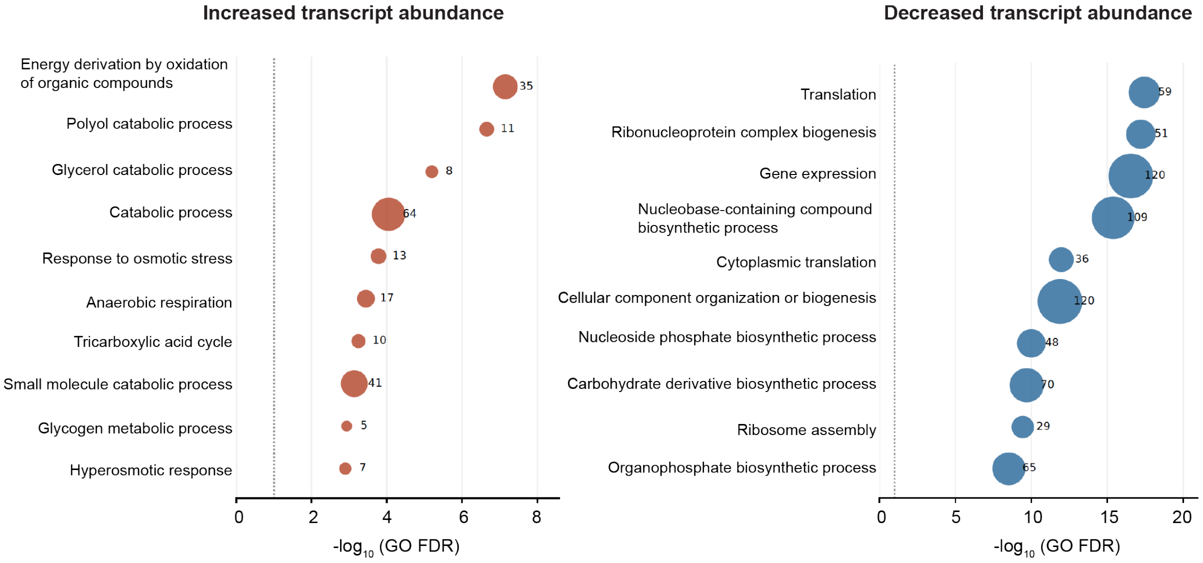

**Figure S7. Gene ontology analysis of transcriptional responses to hyperosmotic treatment.**

Gene ontology (GO) biological-process enrichment analysis of genes with increased (left) or decreased (right) transcript abundance following hyperosmotic NaCl treatment relative to the mock control. The x axis indicates $-\log_{10}$(FDR), and bubble size indicates the number of genes associated with each GO term. Osmotic-stress-related process, including “response to osmotic stress” and “hyperosmotic response”, were significantly enriched among genes with increased transcript abundance, supporting the physiological validity of the hyperosmotic perturbation.

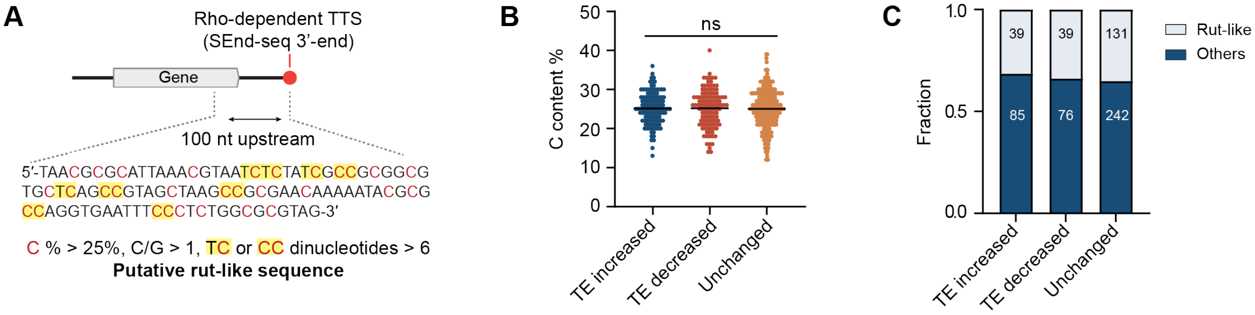

**Figure S8. Upstream C-rich sequence features do not distinguish osmotic-stress responses of Rho-dependent terminators.**

(**A**) Schematic of upstream sequence analysis of Rho-dependent transcription termination sites (TTSs) identified by SEnd-seq. The 100-nt sequence immediately upstream of each Rho-dependent TTS was analyzed in the transcriptional orientation. A sequence was operationally classified as rut-like when it contained >25% C, a C/G ratio >1, and >6 TC or CC dinucleotides; all other sequences were classified as not meeting the rut-like criteria. These sequence-based categories represent operational classifications and do not establish functional Rho-loading sites.

(**B**) Distribution of C content within the 100-nt upstream regions of Rho-dependent TTSs classified as having increased termination efficiency (TE), decreased TE, or unchanged TE following hyperosmotic treatment. Statistical significance was assessed using Welch’s one-way ANOVA followed by Dunnett’s T3 multiple-comparisons test.

(**C**) Fraction of Rho-dependent TTSs containing upstream sequences that met the rut-like criteria defined in (A), grouped according to their TE response to hyperosmotic treatment. Rut-like sequences were identified in 39/124 (31.5%) terminators with increased TE, 39/115 (33.9%) terminators with decreased TE, and 131/373 (35.1%) unchanged terminators. Rut-like sequence features therefore did not distinguish the direction of Rho-dependent termination changes during osmotic stress.

**Table S1. DNA template sequences**

| Name | Sequence | Notes |
| --- | --- | --- |
| *Template1* (used in Fig. 1) | AAGATTAATTTAAAATTTATCAAAAAGAGTATTGACTTAAA<br>GTCTAACCTATAGGATACTTACAGCCATATGAGAGTTGAAG<br>TGGAATGGAGAGAATGAAGGATACCTAGGATCCagacaccacaga<br>ccacacacaagacaccacagaccacacacaagacaccacagaccacacacaagacaccacaga<br>ccacacacaagacaccacagaccacacacaagacaccacagaccacacacaagacaccacaga<br>ccacacacagcatgcaacctgttcgtacgtatcgaccgtcgccgtaaactgcctgcgaccatcattct<br>gcgcgccctgaactacaccacagagcagatcctcgacctgttctttgaaaaagttatctttgaaatcc<br>gtgataacaagctgcagatggaactggtgccggaacgcctgcgtggtgaaaccgcatcttttgacat<br>cgaagctaacggtaaagtgtacgtagaaaaaggccgccgtatcactgcgcgccacattcgccagct<br>ggaaaaagacgacgtcaaactgatcgaagtcccggttgagtacatcgcaggtaaagtggttgctaa<br>agactatattgatgagtctaccggcgagctgatctgcgcagcgaacatggagctgagcctggatctg<br>ctggctaagctgagccagtctggtcacaagcgtatcgaaacgctgttcaccaacgatctggatcacg<br>gcccatatatctctgaaaccttacgtgtcgacccaactaacgaccgtctgagcgcactggtagaaatc<br>taccgcatgatgcgccctggcgagccgccgactcgtgaagcagctgaaagcctgttcgagaacct<br>gttcttctccgaagaccgttatgacttgtctgcggttggtcgtatgaagttcaaccgttctctgctgcgc<br>gaagaaatcgaaggttccggtatcctgagcaaagacgacatcattgatgttatgaaaaagctcatcg<br>atatccgtaacggtaaaggcgaagtcgatgatatcgaccacctcggcaaccgtcgtatccgttccgtt<br>ggcgaaatggcggaaaaccagttccgcgttggcctggtacgtgtagagcgtgcggtgaaagagc<br>gtctgtctctgggcgatctggataccctgatgccacaggatatgatcaacgccaagccgatttccgc<br>agcagtgaaagagttcttcggttccagccagctgtctcagtttatggaccagaacaacccgctgtctg<br>agattacgcacaaacgtcgtatctccgcactcggcccaggcggtctgacccgtgaacgtgcaggct<br>tcgaagttcgagacgtacacccgactcactacggtcgcgtatgtccaatcgaaacccctgaaggtcc<br>gaacatcggtctgatcaactctctgtccgtgtacgcacagactaacgaatacggcttccttgagactc<br>cgtatcgtaaagtgaccgacggtgttgtaactgacgaaattcactacctgtctgctatcgaagaaggc<br>aactacgttatcgcccaggcgaactccaacttggatgaagaaggccacttcgtagaagacctggta<br>acttgccgtagcaaaggcgaatccagcttgttcagccgcgaccaggttgactacatggacgtatcca<br>cccagcaggtggtatccgtcggtgcgtccctgatcccgttcctggaacacgatgacgccaaccgtg<br>cattgatgggtgcgaacatgcaacgtcaggccgttccgactctgcgcgctgataagccgctggttg<br>gtactggtatggaacgtgctgttgccgttgactccggtgtaactgcggtagctaaacgtggtggtgtc<br>gttcagtacgtggatgcttcccgtatcgttatcaaagttaacgaagacgagatgtatccgggtgaagc<br>aggtatcgacatctacaacctgaccaaatacacccgttctaaccagaacacctgtatcaaccagatg<br>ccgtgtgtgtctctgggtgaaccggttgaacgtggcgacgtgctggcagacggtccgtccaccgac<br>ctcggtgaactggcgcttggtcagaacatcgGGCTCACCTTCGGGTGGGCCTT<br>TCTGCGTGCAATCCCGAAACAGTTCGCAGGTAATAGTTAGA<br>GCCTGCATAACGGTTTCGGGATTTTTTATATCTGC | Underline: T7A1 promoter<br><br>Red: stall site<br><br>Blue: seven tandem repeats (C-rich)<br><br>Gray: transcribe region<br><br>Orange: T7Te terminator<br><br>Brown: λ tR’ intrinsic terminator |
| *Template2* (used in Fig. 2) | Derived from *Template1*, replaced the terminator sequence:<br>ATAACCCCGCTCTTACACATTCCAGCCCTGAAAAAGGGCAT<br>CAAATTAAACCACACCTATGGTGTATGCATTTATTTGCATAC<br>ATTCAATCAATTGTTATCTAAGGAAATACTTACATATGGTTC<br>GTGC | Pink: λ tR1 Rho-dependent terminator |
| *Template3* (used in Fig. 3) | Derived from *Template2*, deleted the seven tandem repeats | |
| *Template5* | AAGATTAATTTAAAATTTATCAAAAAGAGTATTGACTTAAA<br>GTCTAACCTATAGGATACTTACAGCCATATGAGAGTTGAAG<br>TGGAATGGAGAGAATGAAGGATACCTAGGATgcatgcaacctgttcg | Underline: T7A1 promoter |

| | | |
|---|---|---|
| (used in Fig. S4) | tacgtatcgaccg…accgacctcggtgaactggcgcttggtcagaacatcgAGAATGAAGGATACCTAGGATCCagacaccacagaccacacacaagacaccacagaccacacacaagacaccacagaccacacacaagacaccacagaccacacaca | Red: stall site<br><br>Gray: transcribe region<br><br>Blue: four tandem repeats (C-rich) |
| Cy3-Rut RNA | 5’-Cy3-AAUAACCCCGCUCUUACACAUUCCAGCCCUGAAAAAGGGCAUCAAAUUAAACCACACCUAUGGUGUAUGCAUUUAUUUGCAUACAUUCAAUCAAUUGUUA-3’ | Green: hybridizes to the DNA handle |
| Cy3-Non-Rut RNA | 5’-Cy3-AAUAACGGCGCUGUUACACAUUCGAGCGGUGAAAAAGGGCAUCAAAUUAAAGGACACGUAUGGUGUAUGCAUUUAUUUGCAUACAUUCAAUCAAUUGUUA-3’ | Green: hybridizes to the DNA handle |
| Biotin-DNA handle | 5’-Biotin-GCACGAACCATATGTAAGTATTTCCTTAGATAACAATTGATTGAATGTATGCAAA-3’ | Green: hybridizes to RNA |
| AlexaFluor488-labeled DNA probe | 5’-AlexaFluor488-TCCATTCCACTTCAACTCTCATA-3’ | |

**Table S2. Reported intracellular concentrations of salt components**

| Component | Strain (*E. coli*) | Reported concentration | Measure method | Reference |
| --- | --- | --- | --- | --- |
| $K^+$ | K12 | 11-28 mM (stationary)<br>217-257 mM (log) | Flame photometry | [1] |
| | K12 | 100-280 mM | $^{39}K$-NMR | [2] |
| | K12 | 140-930 mM | Atomic absorption spectroscopy | [2], [3] |
| | FRAG5 | 380-810 mM | Flame photometry | [4], [5] |
| $Glu^-$ | K12 | 30-260 mM | Ethanol extraction, amino acid analyzer | [2] |
| | FRAG5 | 34-340 mM | Enzymatic assay, amino acid analyzer | [4], [5] |
| $Na^+$ | K12 | 67-89 mM | Flame photometry | [1] |
| | YS34 | 8-19 mM | Fluorescent indicator | [6] |
| | MRE 600 | 4-80 mM | $^{23}Na$ NMR | [7] |
| $Cl^-$ | K12 | 21-70 mM (stationary)<br>8-33 mM (log) | Potentiometric titration, $^{36}Cl$ radiotracer | [8] |

**Table S3. Termination efficiencies of previously identified transcription termination sites under mock and hyperosmotic conditions** (separate Excel file)

**Table S4. Upstream sequence features and rut-like classification of Rho-dependent transcription termination sites** (separate Excel file)
